# Developmental Niche Aligns Expansion of Mouse LTR Retrotransposons

**DOI:** 10.64898/2026.12.10.773075

**Authors:** Ten D. Li, Youjia Guo, Beril Tore, Chantal Diallo, N. Adrian Leu, Andrew J. Modzelewski

## Abstract

Long terminal repeat (LTR) retrotransposons are activated in successive waves during mammalian preimplantation development, yet why certain lineages achieve extraordinary evolutionary expansion remains poorly studied. Here we show that a small proportion of mouse LTR lineages disproportionately contribute to genomic copy number and insertion polymorphism. To follow their evolutionary trajectories, we organized LTR elements into 173 mesofamilies and resolved 387,879 individual copies into 10,650 phylogenetically sensible cohorts. We integrated this framework with developmental multiomics and genome-wide CRISPR modulation screens of eleven LTR reporters. Chromatin organization genes were preferentially enriched in activation screens of younger cohorts, while several evolutionarily successful lineages exhibited concordance between their expression window and those of their candidate activators. These observations support a model in which developmental niches facilitate transposable element (TE) specialization and potentially their evolutionary expansion, therefore establishing a framework for connecting the evolutionary history of TEs with the developmental regulations that govern their activity.

## Introduction

LTR retrotransposons occupy about one tenth of the mouse genome and are transcribed in a highly ordered manner during preimplantation development ^1–3^. MTA and MTB elements of the MaLR family are transcribed in the oocyte and the zygote and donate promoters and first exons to maternal transcripts ^4–7^. MT2_Mm, the LTR of MERVL, drives a significant portion of the 2-cell transcriptome, where it supplies promoters to hundreds of chimeric transcripts and marks a totipotent-like state in mouse embryonic stem cells (mESCs) ^5–10^. Elements of the ERVK group, among them the intracisternal A particle (IAP) LTRs, are expressed later and in the germline where they are the main substrate of KRAB zinc finger proteins and SETDB1-dependent silencing ^11–14^. This order is the work of a set of regulators that are now known for a few elements: DUX and the OBOX transcription factors and DPPA2/4, NELFA and ZSCAN4 activate MERVL ^15–23^, and KAP1, SETDB1, CAF-1 and the LSD1 complex repress the same and others ^11,12,24–26^.

The lineages that exploit these windows differ by orders of magnitude in the extent of their expansion. A few LTR groups hold tens of thousands of copies in the reference genome while most hold a few hundred ^27,28^, and the same groups contribute most of the polymorphic insertions across inbred mouse strains ^29–33^. Because copy number records the balance of retrotransposition against loss by selection and drift, the dispersion of this distribution becomes an ideal quantitative fact about transposon success, yet the underlying mechanism remains unsettled. Proposed explanations range from the supply of functional progenitors ^34,35^ and escape from host silencing ^36–38^ to the co-option of host regulatory networks ^39–44^ and ecological limits on the copy number a genome tolerates ^45–47^. The evolutionary unit of most of these works is the subfamily that RepeatMasker assigns to one consensus sequence ^48^. While subfamily labels are useful indices, their boundaries are set by curation. As a result, related subfamilies on a lineage are often counted as separate units and a successful lineage may be dispersed among many labels or concealed within one. The divergence of a copy from its subfamily consensus orders subfamilies by age but does not order the copies inside one subfamily, as the mutations of individual copies and their consensus are not independent ^49,50^. A lineage that expanded in several bursts is therefore indistinguishable from one that expanded once.

In this work, we built units that remove these limitations and assayed the regulators of individual elements. We joined solo-LTR subfamilies into mesofamilies by the similarity of their consensus sequences, aligned all copies of each mesofamily, partitioned the resulting phylogeny into cohorts of related copies, and dated each cohort both by the substitution rates its copies accumulated and the depth of orthology along evolution course. We constructed reporters of eleven LTR copies from seven mesofamilies and profiled their regulators by genome-wide CRISPR activation and interference screening.

## Results

### A few LTR lineages hold most copies and polymorphism

To measure how unevenly LTR elements are distributed among lineages, we enumerated them in the RepeatMasker annotation of mouse GRCm39 reference genome. The annotated loci resolve into 842,102 insertions. Subfamily sizes span four orders of magnitude from a single copy to 54,781 (ORR1B1-int). 492 subfamilies hold fewer than 1,000 copies and account together for 18% of all insertions, 120 subfamilies hold 1,000 to 10,000 copies and account for 40%, and the 17 subfamilies with more than 10,000 copies account for 42% (**Figure 1A**). Under a linear birth process, the copy number of a surviving lineage is geometrically distributed with a mean proportional to the age of that lineage ^51^, we therefore asked whether this inequality exceeds the expectation under a birth process in which lineages do not differ. We parameterized this null with the crown age of the clade that Dfam assigns to each subfamily and a single genome-wide rate of 28.0 insertions per million years (My) ^52^. Observed copy number were more unequal than the null. Among the three clades with the most subfamilies, the Gini coefficient was 0.59 to 0.62 against around 0.50 for the null (**Figure 1B**). The shape of the observed distribution changed little after correction for ancient copies that have diverged beyond detection (**Figure 1C**), and copy number was only weakly related to clade age (**Figure 1D**).

**Figure 1.**
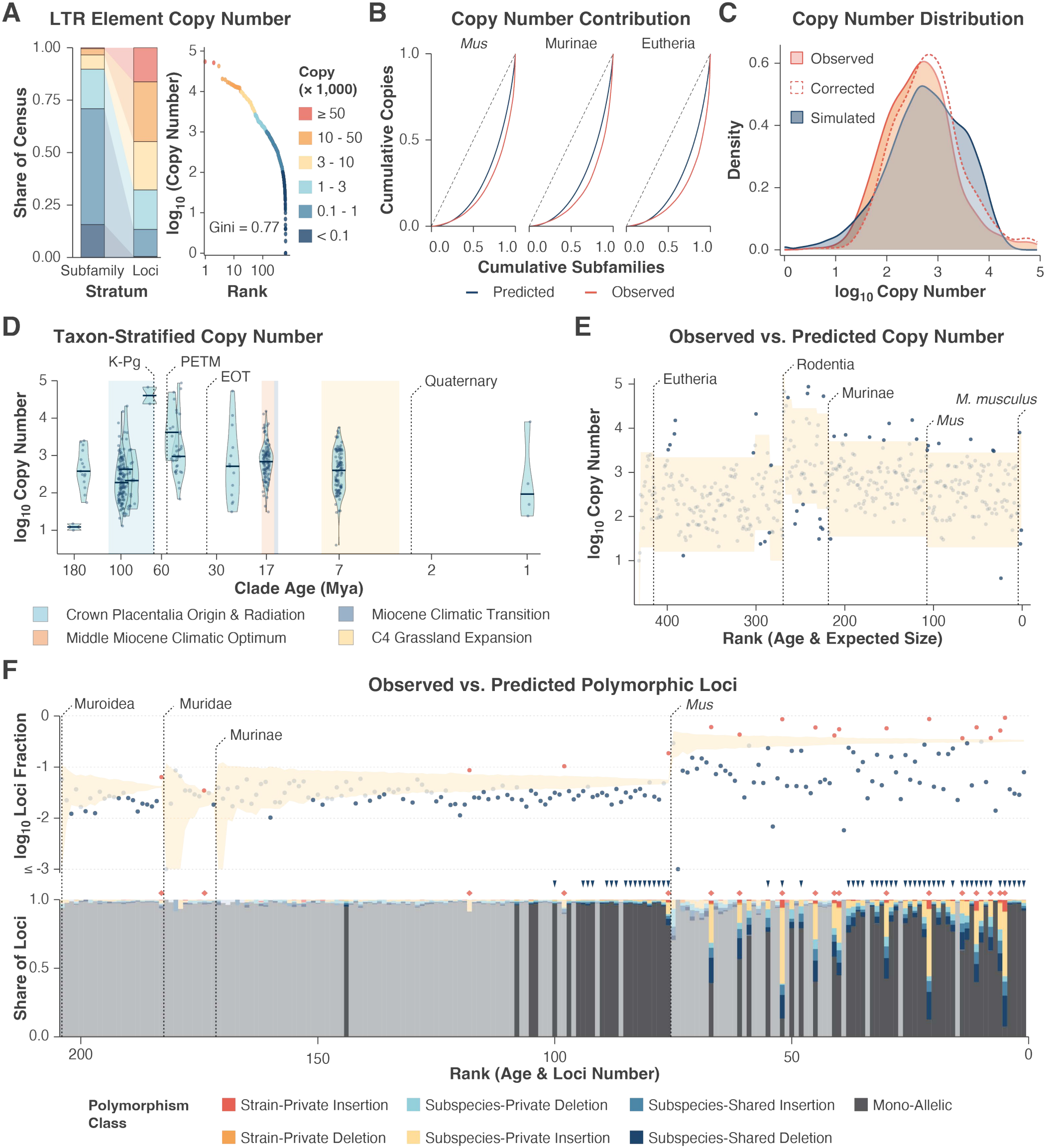
Inequality of copy number and insertion polymorphism of mouse LTRs. **(A)** Left: share of the units (left bar) and of the copies (right bar) in each size class, for the 629 subfamilies; ribbons join the same size class. Right: copy number of each subfamily against its rank, from the largest (ORR1B1-int, 54,781 copies) to the smallest; the points carry the colours of the size classes. Size classes are in thousands of copies. Gini coefficient of copy number, 0.77. **(B)** Lorenz curves of copy number for the subfamilies of the three clades with the most subfamilies (*Mus*, n = 154; Murinae, n = 155; Eutheria, n = 149). Red, observed; blue, geometric null (50 simulated values for each subfamily); dashed line, equal copy number for all subfamilies. **(C)** Density of log₁₀ copy number for the 605 subfamilies on the lineage to *Mus musculus* (red), for the geometric null with one genome-wide rate (blue; 50 simulated values for each subfamily), and for the observed values after the correction for detection loss (dashed line; midpoint at 30% divergence). **(D)** Copy number of the 605 subfamilies by the crown age of their clade. Each point is one subfamily. Bars are median. Dotted lines mark the Cretaceous–Paleogene boundary (K-Pg, 66.0 million years ago), the Paleocene–Eocene Thermal Maximum (PETM, 56.0 million years ago), the Eocene–Oligocene transition (EOT, 33.9 million years ago) and the base of the Quaternary (2.58 million years ago). **(E)** Copy number of each subfamily against the 95% interval of the geometric law at the mean copy number of its clade (band). Subfamilies are in the order of clade age and then of copy number, with the oldest at the left; a dotted line marks the oldest subfamily of each clade, and the six clades with at least 24 subfamilies are named. Red, above the interval (n = 26); blue, below (n = 11); pale, within (n = 568). **(F)** Upper panel: polymorphic share of the loci of 306 solo-LTR subfamilies against the 99% interval of the pooled rate of their clade (band). Red, above the interval (n = 37); dark blue, below (n = 95); pale, within (n = 174). Subfamilies are in the order of clade age and then of the number of loci. Lower panel: composition of the loci of each subfamily. Grey, mono-allelic share of a subfamily in the composition. Colours, polymorphic share by variant type and carrier class. Triangles, composition differs from the other subfamilies of the clade (Benjamini–Hochberg-adjusted *P* < 0.01; n = 32). Diamonds, the 37 subfamilies above the interval of the upper panel.

To identify the subfamilies that depart from the null, we compared each subfamily the 95% interval of the geometric model evaluated at the mean copy number of its clade, which renders the comparison independent of the genome-wide rate. 26 and 11 of 605 subfamilies fell above and below the interval, respectively (**Figure 1E**). Copy number reflects past activity, whereas insertion polymorphism among strains reports recent activity. By re-analyzing long-read assemblies of 20 mouse strains, we computed polymorphic share for each subfamily. Across the 306 solo-LTR subfamilies analyzed, 9.6% of 442,172 loci were polymorphic. Measured against the pooled polymorphism of its clade, 37 subfamilies fell above the 99% interval, 174 within, and 95 below (**Figure 1F**). The 37 subfamilies hold 15% of the reference C57BL/6J insertions but 70% of the non-reference insertions (17,194 of 24,590), among which RLTR10 alone holds 2,928 and three young IAP subfamilies hold 4,540. Excessively polymorphic subfamilies are also distinguished in the early embryos. The subfamilies above the interval differed from the remaining in 7 of 11 signals derived from public chromatin and RNA profiles, where a larger share of their loci was expressed, formed chimeric transcripts, and carried epigenetic modifications (**Figure S1**). Together these data demonstrate that copy number and recent insertions are concentrated in a few LTR lineages.

### Mesofamilies join LTRs along an evolutionary trajectory

We next sought to investigate the underlying mechanism of these lineages’ success. Because the LTR subfamilies expressed during early embryogenesis range from Theria-wide to *Mus musculus*-specific, following a LTR lineage through evolutionary time course demands a unit that groups the copies descended from one another. Accordingly, we grouped subfamilies using a two-step approach (**Figure 2A**). First, having removed internal sequences (**Figure 2B**), we performed pairwise alignment of the remaining Dfam solo-LTR consensus within a class and scored each pair against the 80-80-80 rule ^53^: at least 80% identity over at least 80% of the shorter consensus, across at least 80 aligned positions. 557 pairs among 39,814 satisfied the rule. We defined a core as the largest set of subfamilies in which every pair satisfies it (**Figure 2C**). Cores were then joined into mesofamilies by their member subfamilies selecting the most similar qualifying partner outside their own cores reciprocally (**Figure 2D**). The reciprocity design keeps distinct lineages apart where the connection stops reciprocate (**Figure 2D and S4A**). Finally, we kept 173 mesofamilies with at least 100 copies of at least 200 bp, which hold 522,495 (99.4%) of all entering copies (**Figure 2E**).

**Figure 2.**
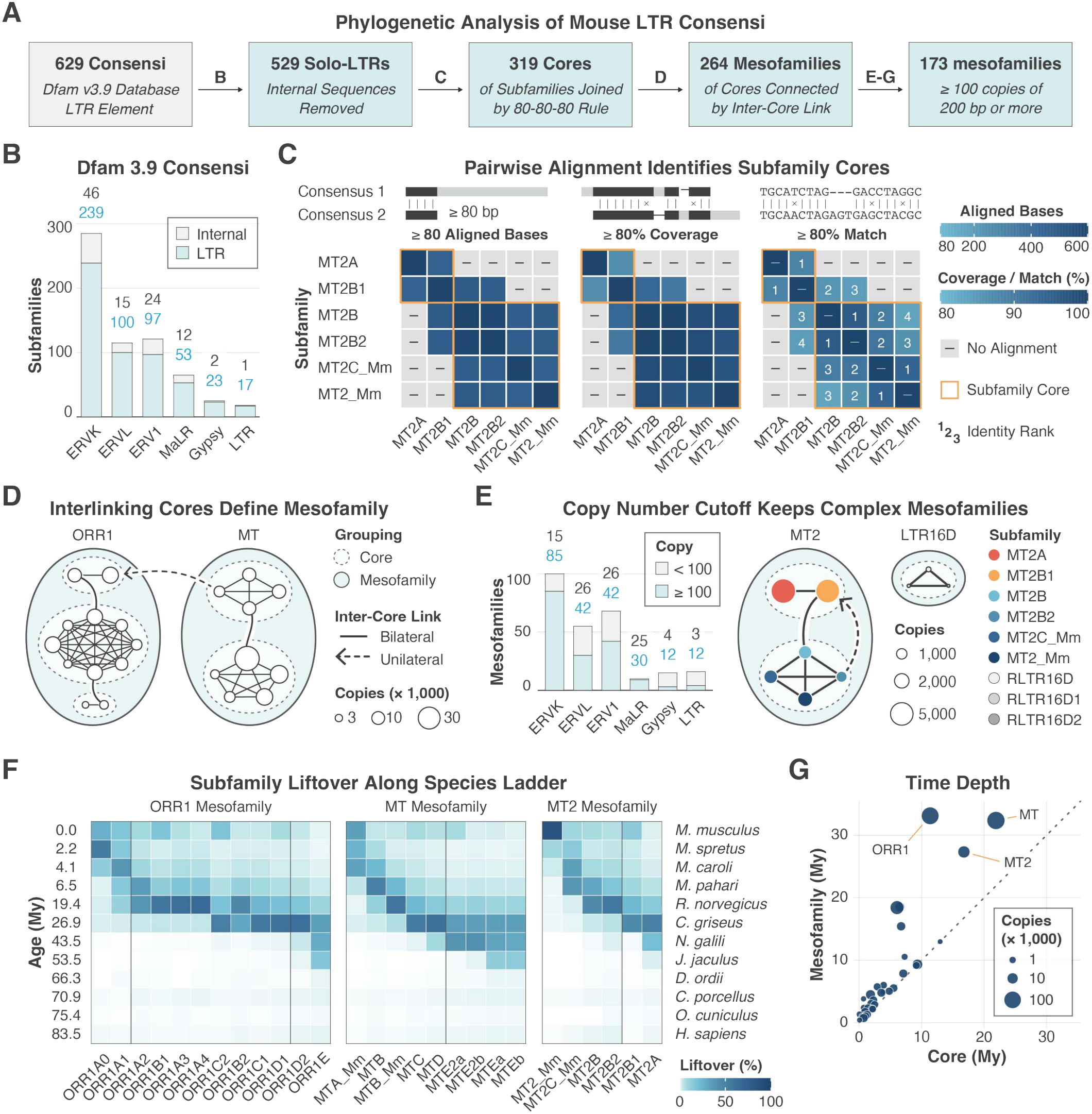
Mesofamilies join LTR subfamilies along an evolutionary trajectory. **(A)** Steps of the grouping with the number of units after each step. The letters on the arrows name the panels that show each step. **(B)** Dfam 3.9 consensus sequences of mouse LTR retrotransposons by class. Blue bars and blue numbers, solo LTRs; grey bars and black numbers, internal sequences. **(C)** The three conditions of the 80-80-80 rule for the 15 pairs of the six MT2 subfamilies. The diagrams above the matrices illustrate each condition. Grey cell with a dash, the pair has no alignment. Orange frame, core. Numbers in the third matrix give the rank of the column subfamily by identity among the partners of the row subfamily. **(D)** Cores and inter-core links of the ORR1 and MT mesofamilies. Circle, subfamily; dashed outline, core; filled ellipse, mesofamily. A solid line between two cores is a reciprocal pair of subfamilies. The dashed arrow is the unilateral selection with direction. **(E)** Left: mesofamilies by class. Blue bars and blue numbers, mesofamilies with at least 100 copies of at least 200 bp; grey bars and black numbers, mesofamilies below this number. Right: the MT2 mesofamily (16,182 copies) and the LTR16D mesofamily (95 copies). **(F)** Where the copies of each subfamily of the ORR1, MT and MT2 mesofamilies stop being shared with other genomes. Rows, the 16 rungs of the species ladder, each one the most distant genome that holds a copy at the orthologous position, with its divergence time from the mouse (My). Vertical lines divide cores. **(G)** Range of time depth among the subfamilies of a mesofamily against the widest range within one of its cores.

We then asked whether a mesofamily spans evolutionary time. We first dated each copy by the divergence time of the most distant species that carries it at the orthologous position ^54^, then calculate the time depth of a subfamily as the mean over its copies. Age generated by this method agrees with the crown age of Dfam clade (Spearman *ρ* = 0.95, n = 420 subfamilies). The subfamilies of a mesofamily form a temporal series, where time depth spans 1.0 to 28.4 My in MT2, 3.4 to 35.7 My in MT, and 3.7 to 36.8 My in ORR1 (**Figure 2F**). Among the 34 mesofamilies with more than one core, the range of time depth of the mesofamily exceeded that of its widest core in 26, and by more than 10 My in five (**Figure 2G**). Of the 892 pairs of subfamilies within a mesofamily, 102 differ by at least 10 My, against 13 of the 332 pairs within a core, and the number of links separating two subfamilies increased with their difference in time depth (**Figures S4B and S4C**). A mesofamily therefore traces an LTR lineage through tens of millions of years of sequence divergence.

### Cohorts resolve expansion history within mesofamily

To resolve when and how a mesofamily expanded, we inferred the phylogeny of its copies in C57BL/6J by building approximately maximum-likelihood tree and collapsed poorly supported branches (**Figure 3A**). We then partitioned each tree into groups of related copies. Distances were taken over internal branches, so that two copies are separated by the substitutions they share with other copies rather than those private to each. Each tree was cut into the smallest number of pieces within which no two copies lie further apart than half the mean pairwise distance of the mesofamily ^55^. A cohort is defined as such a connected part of the tree with at least 10 copies (**Figure 3B**). This yielded 10,650 cohorts with a median of 18 copies, which comprise 387,879 of the 522,495 copies (74%). 7,847 of the 10,650 contain copies of two or more subfamilies.

**Figure 3.**
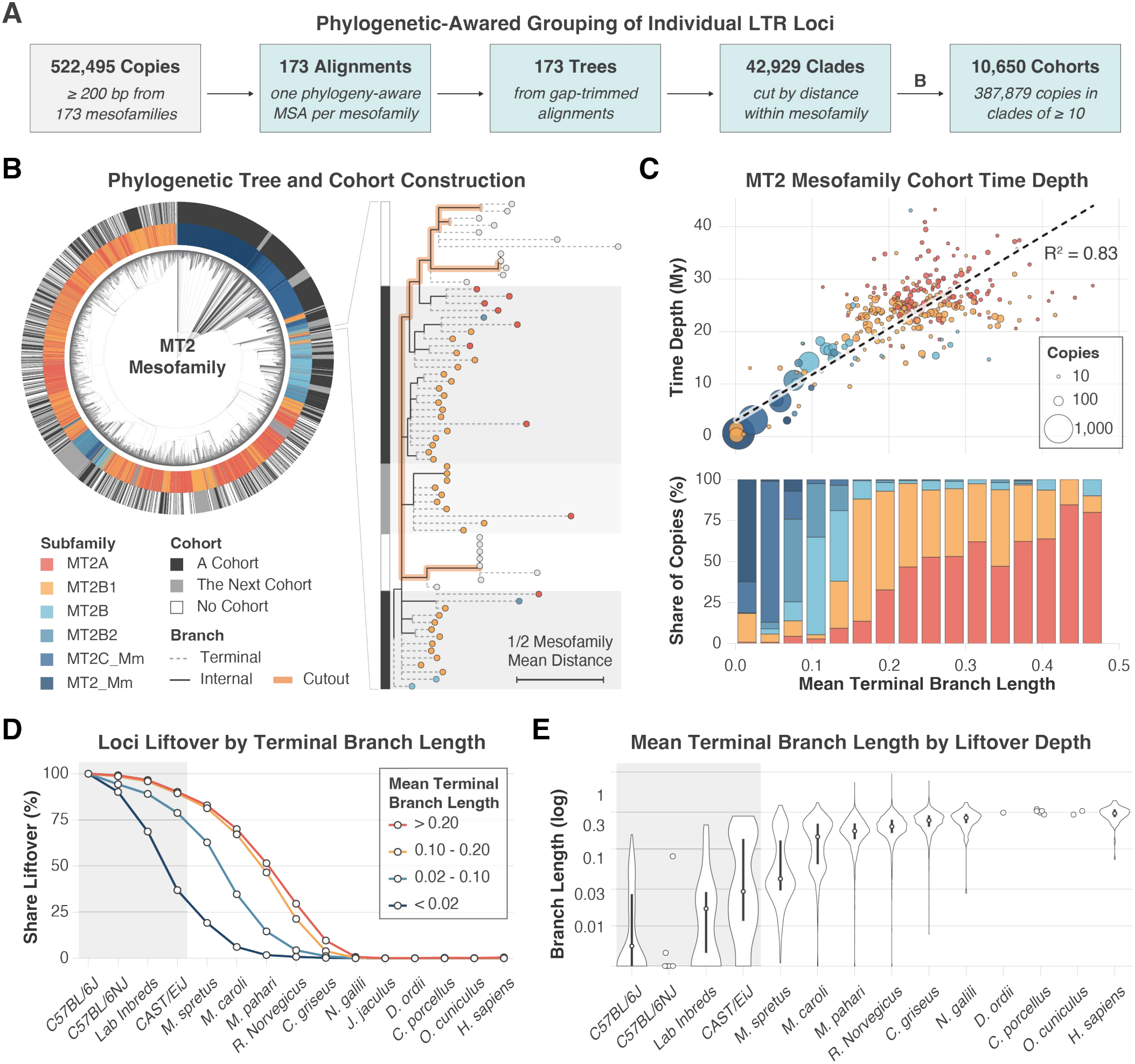
Shared and Subfamily-Selective Regulatory Architectures. **(A)** Steps from copies to cohorts, with the number of units after each step. **(B)** Left: phylogeny of the 16,182 copies of the MT2 mesofamily after the collapse of the branches. Inner ring, subfamily of each copy. Outer ring, cohorts. Right: one subtree of 69 copies, with branch lengths in substitutions per site. Solid lines, internal branches; dashed lines, terminal branches; scale bar, half the mean distance between two copies of the mesofamily (0.519). The subtree holds two cohorts (10 and 39 copies) and 20 copies in no cohort. **(C)** Top: time depth against mean terminal branch length for the 306 cohorts of MT2. Color is the subfamily with the most copies in the cohort. Dashed line, least-squares fit in which a cohort is weighted by its copies (*R*² = 0.83). Bottom: subfamily composition of the copies of the cohorts in interval of 0.03 substitutions per site. **(D)** Share of the loci that are present at the orthologous position in each genome. Cohorts are grouped by substitutions per site (n = 226, 1,074, 4,206 and 5,078 cohorts, from the youngest to the oldest group). Grey box, mouse strains. Lab inbreds, C3H/HeJ, BALB/cJ, NOD/ShiLtJ and 129S1/SvImJ. The point of *C. griseus* includes *Mesocricetus auratus*, that of *J. jaculus* includes *Allactaga bullata*, and that of *C. porcellus* includes *Heterocephalus glaber*. **(E)** Age of 10,584 cohorts by the most distant genome in which at least half of the resolved loci of the cohort are present. Violins, classes with at least 20 cohorts; white point, median; thick line, interquartile range. Grey points, cohorts of the classes with fewer than 20 cohorts. Branch length below 0.003 are drawn at 0.003.

We dated each cohort using two independent approaches. The first is the mean terminal branch length of all member copies, measured as substitutions per site. The second is the mean of their orthology-based time depths. Using the MT2 mesofamily as a benchmark, the two measurements agree with each other across its 306 cohorts at a spearman *ρ* = 0.57 and *R*² = 0.83, with dominant member subfamilies in each cohort replacing one another along the age axis (**Figures 3C and S5A**). The agreement holds genome wide. Of the loci in cohorts younger than 0.02 substitutions per site, 37% are present in CAST/EiJ, 19% in *Mus spretus* and 0.8% in the rat; of the loci in cohorts of 0.20 or more, the corresponding shares are 90%, 83% and 30% (**Figure 3D**). The difference persists among the loci whose flanking sequence is resolved in the other genome (55% against 99.5% in *M. spretus*; **Figure S5B**). The median cohort age increased with the most distant genome that shares at least half of the loci of a cohort, from 0.017 substitutions per site for laboratory strains to 0.041 for *M. spretus*, 0.17 for *Mus pahari* and 0.24 for hamsters (**Figure 3E**). We therefore used the tree to define the cohort, and the orthology-based time depth to place cohorts in time. These results show that cohorts resolve a mesofamily into successive waves of insertion that subfamily labels do not.

### CRISPR modulation recovers known LTR regulators

To identify the genes that act on a cohort, we constructed reporter from 11 copies from 10 subfamiles, 8 cores, and 7 mesofamilies of four LTR classes (**Figure 4A**). The copies were chosen from LTR loci with expression in oocytes and preimplantation embryos (**Figures S6A and S6B**) and represent various degree of success, covering 24.4 My of time depth, 0 to 92% of polymorphism, and 1.0 to 105.7 × median cohort sizes within their respective mesofamilies (**Figures 4B and S7**). Each LTRs were cloned from C57BL/6J genomic DNA and placed downstream of a CD90.1-P2A-mScarlet cassette. We tested whether the reporters respond to their endogenous regulators by microinjecting the MT2_Mm reporter into developing zygotes. Consistent with an expression profile of endogenous MT2_Mm, mScarlet signal was detected during the 2-cell to 4-cell stage (**Figure 4C**), demonstrating that the reporter could capture lineage-specific regulatory signal that act on its LTR in embryo.

**Figure 4.**
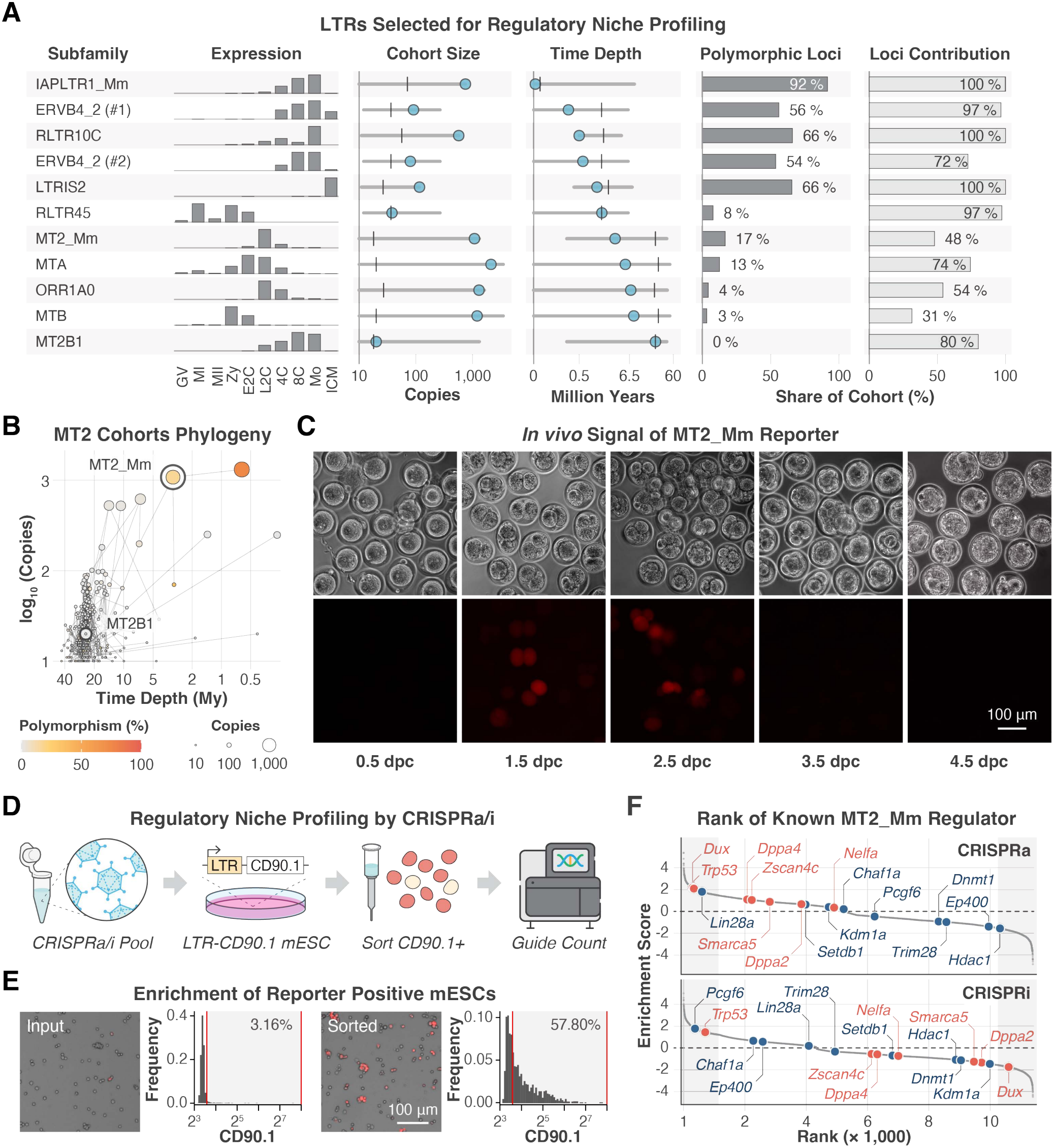
CRISPR activation of the MT2_Mm reporter recovers known activators of MERVL. **(A)** The 11 reporter copies. Expression, the mean normalised count of the copy as a share of the highest level of that copy. Cohort Size and Time Depth: grey line, the range over the cohorts of the mesofamily; black tick, the median cohort; point, the reporter cohort. Loci Contribution, the share of the reporter cohort that carry the subfamily name of the reporter copy. **(B)** Phylogeny of the MT2 mesofamily. Point, one cohort; grey line, a cohort and its parent cohort on the tree of the mesofamily. Ring and name, the reporter cohort. **(C)** The MT2_Mm reporter in preimplantation embryos at 0.5 to 4.5 *dpc*. Top, bright field; bottom, mScarlet. Scale bar, 100 µm. **(D)** Schematic diagram of the screen process. Each LTR copy is placed upstream of a CD90.1-P2A-mScarlet reporter cassette and stably integrated into the genome of mouse embryonic stem cells (mESCs) along with a CRISPRa or CRISPRi cassette. Cells of transduced population were sorted for CD90.1, and the guides of the sorts and of the unsorted population were counted. **(E)** mScarlet positive cell count before and after sorting for the MT2_Mm reporter in CRISPRa. Red lines, the limits of the gate; the number is the share of the cells within it. n = 1,267 and 1,429 cells. **(F)** Placement of targets in the order of the enrichment score for the MT2_Mm reporter in CRISPRa (top) and CRISPRi (bottom). Grey bands, the 90 and 10 percentiles. Red, published MERVL activators; blue, published repressors.

For each reporter, we transduced a genome-wide CRISPR activation library and a genome-wide CRISPR interference library separately ^56^, and enriched CD90.1-positive cells from the transduced population by magnetic sorting. The sort raised mScarlet positive cells from 3.2% to 58% (**Figure 4E**). We sequenced the guides of five independent sorts and compared the sorts with the unsorted sample ^57^. MT2_Mm was used as benchmark of the screen for its well-characterized regulators. Known MT2_Mm activators ranked on the enriched side of the CRISPRa screen and fell to the depleted size of the CRISPRi screen except for *Trp53*, whereas known MT2_Mm repressors did not show this contrast (**Figure 4F**). We therefore based further analyses on the activation screens.

### LTR regulators are biased by cohort age and developmental niche

Because each screen ranked genes for one LTR, we then asked whether certain gene classes ranked differently across cohorts by calculating rank-sum z-score for transcription factors and chromatin organization genes ^58^, and seven sets of stage-specific genes expressed in embryo (**Figure 5A**). The two function sets diverge along the age of the cohort, with the chromatin organization set declines with time depth and the transcription factor set increases (**Figure 5B**). The high-ranking regulator classes thus shift with age from chromatin organization in the young cohorts to transcription factors in the old. Of note, the two highest transcription factor values belong to the MTA and MTB cohorts, both belong to the MT mesofamily of MaLR, which is the largest mesofamily in the mouse genome (122,535 copies).

**Figure 5.**
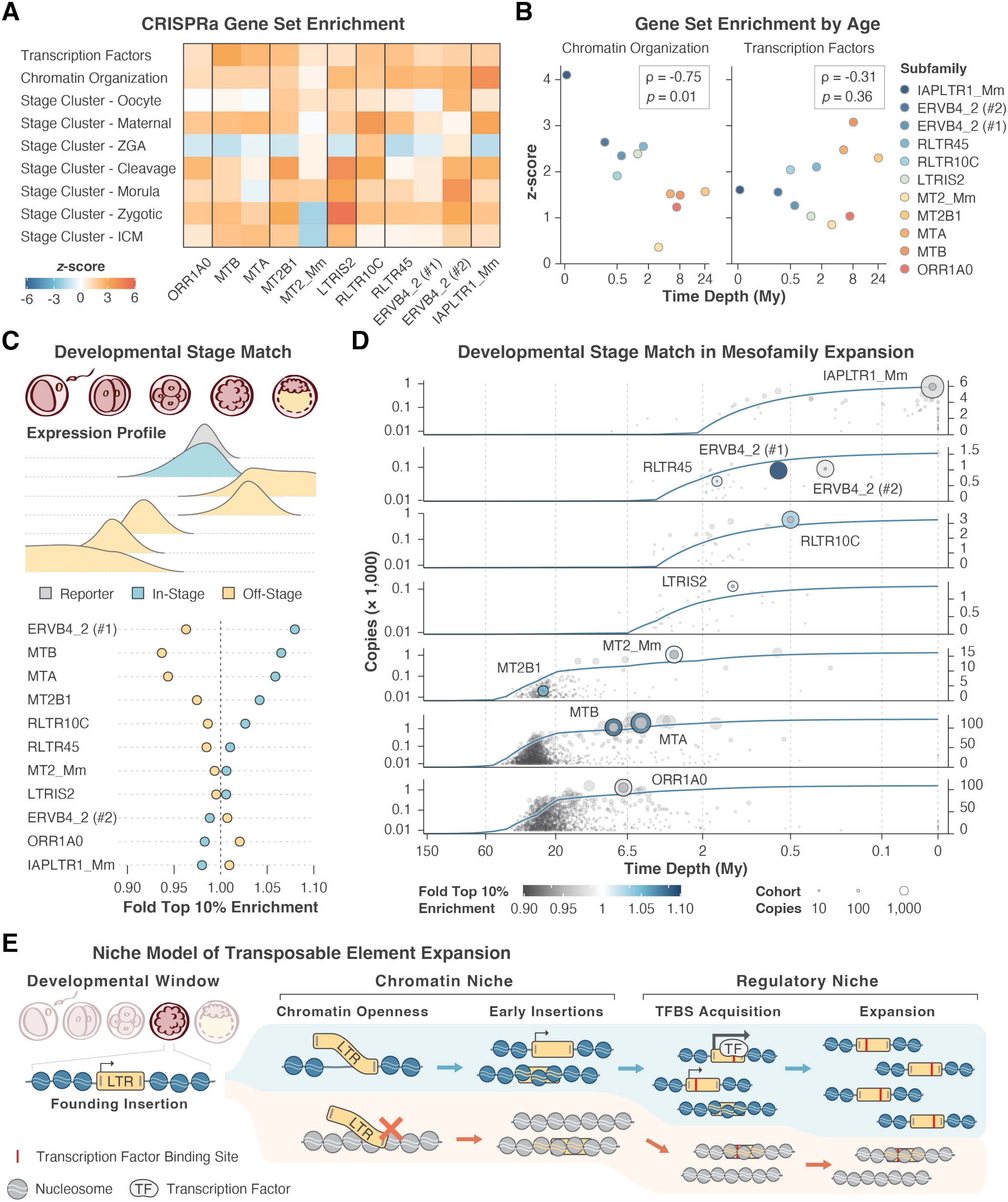
Regulator class and niche preference of LTR cohorts. **(A)** Rank-sum *z*-score of nine sets of genes in each of the CRISPR activation screens. Red, the targets of the set lie nearer the top of the ranking. Cohorts are grouped by mesofamily (black lines). **(B)** Scores of transcription factors and chromatin organization genes against the time depth of the reporter cohort. **(C)** Stage match of each reporter in CRISPRa screening. Top: schematic diagram of in- and off-stage genes. Bottom: fold enrichment of the targets of two groups of genes in the top tenth of the ranking. Values above the null at *P* < 0.05 from 20,000 random splits: ERVB4_2 (#1), MTB, MTA_Mm. **(D)** The reporter cohorts in the expansion of their mesofamily. Grey point, one cohort; left y axis, copy number; right y axis, cumulative copy number as shown by blue line. **(E)** Model of niche-dependent LTR expansion. An element that inserts in a developmental window first gains copies where the chromatin of that window is open, then acquires transcription factor binding sites that hold the window open for its later copies; an element that acquires neither stays small.

We reason that if an LTR exploiting the developmental niche, the genes that act on it should exhibit rather similar expression profile as the LTR. We thus defined the expression window of a reporter as the stages in which its LTR attains at least half of its highest normalized expression across all preimplantation stages, and categorized genes into two groups: the in-stage group in which the genes are of the same window as the LTR or the stage immediately preceding it, and the off-stage group comprising the remainder. We measured the fold enrichment of each group’s share in the 90^th^ percentile of the ranking over their same share among all genes (**Materials and Methods**). 8 of 11 cohorts are enriched for the in-stage group, with three reach statistical significance where the expected number is 0.55 (**Figure 5C**). Interestingly, the three highly stage-matched cohorts are placed at peaks of copy gain in their mesofamilies. MTA and MTB are cohorts of the MT mesofamily at 5.3 and 8.1 My, within the second of its three phases of expansion. ERVB4_2 (#1) is a cohort of RLTR45 at 0.61 My, within its single expansion phase (**Figure 5D**). Each of the three occupies the peak interval of the expansion rate of its phase. However, stage match does not show correlation with expansion rate among the assayed cohorts, suggesting that the match is a property of the individual lineage and the stage it exploits.

## Discussion

Three results of this work bear on the question of why a few LTR lineages became extraordinarily successful. First, the copy number and insertion polymorphism in a few lineages exceed what a neutral birth model allows. Second, a phylogeny of copies resolves a mesofamily into cohorts whose two independent clocks agree, which converts a lineage from a single number into a series of dated expansion events. Third, the genes that show stronger effect in a genome-wide screen of an LTR depend on the age of the cohort that carries that copy. The mesofamily and cohort are the units where this study is done. A subfamily label joins copies by their similarity to one curated consensus and therefore mixes copies of different ages and divides one continuous lineage into isolated groups, whereas a cohort generated by a phylogeny-aware approach resolves units that its annotation label does not, as they did for the simian-enriched subfamilies in primates ^59^. Additionally, the agreement between phylogeny- and ortholgy-based time depth constrains the alternative reading of divergence data where a wide range of divergence is interpreted as a prolonged period of activity. In the mesofamilies examined here, that range resolves into cohorts with separate time depths.

The shift from chromatin genes to transcription factors with the age of a cohorts accords with what is known of the two ends of that range. The IAP lTRs, among the youngest ERVK insertions, are the major substrate of KRAB zinc finger proteins and SETDB1-dependent heterochromatin, and their activity in the embryo is determined by whether that heterochromatin is assembled ^11–14,60,61^. By contrast, older MaLR and MERVL elements carry binding sites for the factors of the stage they exploit, and single factors such as DUX, DPPA2/4, and OBOX broadly activate almost. Entire subfamilies ^15–20^. From the host side, our screens place these two regimes on a single axis and show that the transition between them follows the age of the lineage rather than its class of element alone. From the LTR side, the stage match points the same direction. The LTRs and their activators are expressed in the same window, which is what one would expect if the element read the regulatory state of a developmental stage rather than a dedicated set of regulators.

The highly successful MT mesofamily brings the two readings together. MTA_Mm and MTB carry the two highest stage concordance in this study, and the activation of the two cohorts overlap the window where MaLR promoters supply the first exons of maternal transcripts ^4–7^. At the same time, MT is the largest LTR lineage in the mouse genome, with 122,535 copies in nine subfamilies that span a time depth of 3.4 to 35.7 My, with MTA_Mm being one of the four subfamilies whose copy number and insertion polymorphism both exceed the expectation of their clade. We therefore propose that an LTR lineage can rapidly expand by occupying a development niche in a two-step fashion (**Figure 5E**). First is the passive phase: a founding insertion lands in a permissive genomic region opened during a development window, and the copies it produces are expressed and tend to insert to the same chromatin niche wherever that permissive state extends. Then is the active phase: subsequent lineages acquire binding sites of transcription factors that are specifically expressed during the development window, further consolidating the niche.

## Resource Availability

### Lead Contact

Further information and requests for resources and reagents should be directed to and will be fulfilled by the lead contact, Andrew J. Modzelewski.

### Materials Availability

Reagents, plasmids, and cell lines generated in this study are available upon reasonable request and completion of any required material transfer agreements.

### Data and Code Availability

CRISPRa and CRISPRi screen datasets generated in this study have been deposited in GEO database under accession number XXXXXXX. Publicly available datasets used in this study are listed in the Key Resource Table.

Uncropped microscopy images are available on Mendeley Data under XXXXXXXX.

Any additional information required to reanalyze the data reported in this paper is available from the lead contact upon request.

## Acknowledgments

The authors thank XXXXXXX for insightful advice, technical assistance, and reagents; XXXXXX for stimulating discussion; and member of the Modz lab for their support.

This work was supported by the Intramural Research Program of the NIH, the National Institute of General Medicine (NIGMS) (GM155075 to A.J.M.), the National Institute of Child Health and Human Development (NICHD) (HD096108 to A.J.M.), the Beckman Young Investigator Award (52534 to A.J.M.), the Searle Foundation (to A.J.M.), and the David and Lucile Packard Foundation Fellowship (to A.J.M.). T.D.L. was supported by the Japan ALS Association (JALSA).

## Author Contributions

Conceptualization, A.J.M. T.D.L., and Y.G.; methodology and investigation, T.D.L., Y.G., B.T., C.D., N.A.L., and A.J.M.; resources, A.J.M.; software, formal analysis, Y.G.; visualization, T.D.L. and Y.G.; writing, review and editing, T.D.L., Y.G. and A.J.M.; project administration, A.J.M. and T.D.L.; supervision, funding acquisition, A.J.M.; all authors read and agreed on the content of this paper.

## STAR★Methods

### Experimental Model and Subject Details

#### Mice

All animal experiments were performed in accordance with institutional and federal regulatory guidelines. The animal care and use protocol (807223) was reviewed and approved by the University of Pennsylvania IACUC. Mice were maintained under specific pathogen-free, temperature-controlled conditions on a 12 h light/dark cycle with ad libitum access to food and water in the animal facility at the School of Veterinary Medicine, University of Pennsylvania. C57BL/6J female mice (3-5 weeks old) and C57BL/6J male mice (8 weeks old) were purchased from The Jackson Laboratory (Bar Harbor, Maine). Timed matings were set up in the afternoon and checked the following morning; detection of a vaginal plug was designated as 0.5 *dies post coitum* (*dpc*).

#### Mouse Embryos

Female mice (3-5 weeks old) were superovulated by intraperitoneal injection of 5 IU PMSG (Medix Biochemica, 493-10) at 13:00, followed 48 h later by 5 IU hCG (Sigma Aldrich, CG5-1VL). After hCG injection, females paired overnight with C57BL/6J stud males (3-8 months old). At 9:30 the following day, cumulus-oocyte complexes containing E0.5 zygotes were collected from the oviductal ampulla into 50 μL droplets of Advanced KSOM (Sigma Aldrich, MR-101-D) overlaid with liquid paraffin (Nacalai Tesque, 26137-85). Cumulus cells were removed by adding 35 μL M2 Medium containing hyaluronidase (Sigma Aldrich, MR-051-F) and incubating for 1 min, followed by five washed in 50 μL Advanced KSOM. Zygotes were then transferred into 20 μL equilibrated Advanced KSOM droplets under liquid paraffin and cultured at 37°C in a humidified tri-gas incubator (5% O2, 5% CO2; balance N2).

#### Cell Lines

**Mouse embryonic stem cells (mESCs)** were derived from blastocyst outgrowth of C57BL/6J mice and maintained feeder-free on gelatin-coated plates in ESC medium consisting of KnockOut DMEM (Gibco, 10829018) supplemented with 10% v/v ESC-qualified FBS (Sigma Aldrich, ES-009-B; or Gibco 16141-079), 100 U/mL penicillin and 100 μg/mL streptomycin, 2 mM GlutaMAX (Gibco, 35050061), 0.1 mM MEM Non-Essential Amino Acids (Gibco, 11140050), 55 μM 2-mercaptoethanol (Gibco, 21985023), 10^3^ units/mL mouse recombinant LIF (Gibco, A35935), 1 μM PD0325901 (Stem Cell Technologies, 100-0248), and 3 μM CHIR99021 (Stem Cell Technologies, 100-1042). Cells were maintained at 37°C in 5% CO_2_ and passaged Every 3 to 4 days. For passaging, cells were dissociated to single cells using TrypLE Express (Gibco, 12604013) for 5 min at room temperature and replated at 3.5 × 10^4^ cells/cm^2^. Low passage cells were cryopreserved in CELLBANKER 1 medium (Iwai North America, 11910) at 1 × 10^6^ cells/mL.

### Method Details

#### Census of LTR retrotransposons

We used the RepeatMasker annotation of the mouse reference genome GRCm39 (mm39.fa.out, UCSC Genome Browser) [RepeatMasker version and repeat library: to be added]. We kept the chromosomes 1 to 19, X, Y and M and the 629 subfamilies of the repeat class LTR, which comprise solo-LTR and internal-sequence names. Fragments that RepeatMasker assigned to one insertion (the same chromosome and the same ID) were joined ^62^. A joined insertion took the name of its fragment with the highest alignment score, the sum of the fragment lengths, and the length-weighted mean of the fragment divergence. The 1,102,714 annotated fragments gave 842,102 insertions. A copy is one joined insertion.

#### Clade age

Each subfamily took the clade of its Dfam family record ^27^, and each clade took its crown age in TimeTree ^52^. The 15 clades have ages from 0.60 My (*Mus musculus*) to 180 My (Mammalia), and 627 of the 629 subfamilies have an age. A subfamily group took the clade and the age of its oldest member. The clades that are not on the lineage to *Mus musculus* (Primates, Haplorrhini and *Rattus*; 22 subfamilies) were left out of Figures 1C to 1E, which use 605 subfamilies with 840,696 copies.

#### Null model of copy number

The copy number of unit *i* was modelled as *N_i_* = 1 + *G_i_*, where *G_i_* is geometric with success probability 1/*μ_i_*, the size law of a linear birth process conditional on survival ^51^. The mean is *μ_i_* = *λt_i_*, with *t_i_* the clade age in My and *λ* = ∑*_i_ N_i_* / ∑*_i_ t_i_* over the dated units: 37.16 insertions per My for subfamily groups (453 units) and 28.01 for subfamilies (627 units). We drew 1,000 values for each unit. For each clade and for all units together, the coefficient of variation, the Gini coefficient and the share of the largest units were computed in each of the 1,000 draws; we report the mean and the 2.5th and 97.5th percentiles. The Gini coefficient of the sorted values *x*_(1)_ ≤ ⋯ ≤ *x*_(*n*)_ is

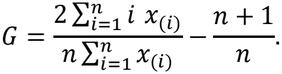

Observed copy numbers were compared with all simulated copy numbers of the same set by a two-sample Kolmogorov–Smirnov test. The Lorenz curves and the densities of Figure 1B and C use 50 draws for each unit. For Figure 1E, the interval of a clade is the 2.5th to 97.5th percentile of the geometric law with the mean observed copy number of that clade, and the expected number of subfamilies outside the interval is the exact tail mass of the law summed over the subfamilies (29.8).

#### Correction for detection loss

The probability that a copy with divergence *d* (in percent) from its consensus is annotated was modelled as *p*_det_(*d*) = 1/(1 + *e*^(*d*−*d*_50_)/*s*^). For a subfamily, *d* is its median divergence. The corrected copy number is the observed copy number divided by *p*_det_(*d*). Figure 1C shows *d*_50_ = 30 and *s* = 2, which gives a mean detection of 0.77 over the 605 subfamilies, near the 76% detection that was measured for ancient full-length MIR copies ^63^.

#### Insertion polymorphism

Insertion and deletion variants were generated by re-analyzing data of Ferraj *et al.* ^30^ (Table S2). The GRCm39 reference was counted as one more genome of the panel. The analysis kept the subfamilies with an age and with a median divergence of at most 25%. A reference insertion was counted as absent from a strain when one deletion variant covered at least 80% of its length (*n*_del_). The non-reference insertions of a subfamily are the insertion variants with that subfamily as annotation (*n*_ins_). The polymorphic share is *f* = (*n*_del_ + *n*_ins_)/(*n*_ref_ + *n*_ins_). Internal sequences were left out. The interval of Figure 1F was computed for the clades with at least 2 subfamilies and at least 200 reference insertions. For clade *s*, the pooled rates are *q_s_* = ∑*n*_del_/∑*n*_ref_ and *r_s_* = ∑*n*_ins_/∑*n*_ref_, and the expected share is (*q_s_* + *r_s_*)/(1 + *r_s_*). For a unit with *n* reference insertions we drew *D* ∼ Binomial(*n*, *q_s_*) and *I* ∼ Poisson(*r_s_n*) 1,000 times and took the 0.5th and 99.5th percentiles of (*D* + *I*)/(*n* + *I*) as funnel limits ^64^.

Each variant was classified by its carriers. The strains form four groups: the classical laboratory strains (8 independent lineages), CAST, PWK with PWD, and WSB. The Collaborative Cross lines do not define a class. A variant is strain-private when its carriers are in one classical lineage only, subspecies-private when its carriers are in one of the four groups only, and subspecies-shared when its carriers are in two or more groups. The composition test used the subfamilies with at least 20 classified variants in clades with at least 8 such subfamilies. The expected proportions of the six classes for a subfamily are the pooled proportions of all other tested subfamilies of its clade. The statistic is the Pearson *X*^2^ of the observed against the expected counts; its *p* value comes from 1,000 multinomial draws and was adjusted within each clade by the Benjamini–Hochberg method ^65^.

#### Chromatin states and expression

The following public chromatin profiling data were processed uniformly: H3K4me3 (GSE98149, GSE71434, GSE73952) ^66–68^, H3K27ac (GSE207222, GSE72784) ^69,70^, H3K9me3 (GSE98149) ^66^, H3K27me3 (GSE98149, GSE76687, GSE73952, GSE264193) ^66,68,70–72^, H3K36me3 (GSE112834, GSE264193) ^72,73^, H3K4me1 (GSE179937), H3K27me2 (GSE264193) ^72^, H2AK119ub1 (GSE153496) ^74^ and ATAC-seq (GSE66390) ^75^. Reads were quality-controlled with fastp v0.24.0) ^76^ and aligned with Bowtie 2 v2.5.4 (-k 25) ^77^; multi-mapped reads were allocated with Allo v1.2.0 (-max 25) ^78^, and reads were counted over LTR copies with featureCounts v2.1.1 ^79^. Counts were scaled to one million counted reads, and the signal of a copy is the ratio of the scaled count of the mark to that of the matched input of the same stage. A copy is positive for a mark at a stage when this ratio is at least 2. For expression, the following public RNA-seq data were re-analyzed: from zygote to the 16-cell stage (GSE225056) ^80^, from oocytes to the inner cell mass (GSE71434) ^67^, and from oocytes and zygotes (GSE165782) ^81^. Reads were aligned to GRCm39 with STAR v2.7.11b ^82^ (--outFilterMultimapNmax 100 --winAnchorMultimapNmax 100) and counted for each copy and each gene of GENCODE vM37 ^83^ with TElocal v1.1.1 ^84^. A copy is expressed when it has at least 5 reads in at least 3 libraries. Chimeric transcripts were called from the splice junctions of a two-pass STAR alignment of the same libraries. A chimeric transcript is defined as when a junction joins a TE to an exon of GENCODE vM37 or of a transcript assembled from these libraries with StringTie v2.2.1 ^85^ and merged with TACO v0.7.3 ^86^.

#### Cores and mesofamilies

Consensus sequences were taken from the curated subfamilies of Dfam 3.9 ^27^. The internal sequences were removed. Each pair of consensus sequences of same LTR class was aligned with a semi-global alignment where end overhangs are free using pwalign v1.10.0 ^87^ (type = “overlap”; match +2, mismatch −3, gap opening −5, gap extension −2). With *m* matched and *x* mismatched positions, identity is *m*/(*m* + *x*) and coverage is (*m* + *x*)/*L*_min_, where *L*_min_ is the length of the shorter consensus; gap columns are not counted. A pair passes the 80-80-80 rule ^53^ when identity ≥ 0.80, coverage ≥ 0.80 and *m* + *x* ≥ 80. A core is a set of subfamilies of one class in which each pair passes and has the largest total copy number. Each subfamily then selected one partner with the highest identity among those that pass the rule but lie outside its core. Cores are joined when a pair of their subfamily members reciprocally selected each other. A mesofamily is a connected component of the cores under the selections. For the phylogenies, RepeatMasker fragments with the same ID, name, chromosome and strand were joined into one copy. A group of fragments was divided where the consensus coordinate restarts by more than 15 bp ^62^. For a provirus with two LTRs, the 5′ LTR was kept. Copies of at least 200 bp were kept, and mesofamilies with at least 100 such copies were analyzed.

#### Time depth

Orthology was tested against 18 assemblies at 15 divergence times from the mouse using TimeTree 5: *Mus spretus* (2.2 My; GCA_921997135.2), *Mus caroli* (4.1 My; GCF_900094665.2), *Mus pahari* (6.5 My; GCF_900095145.1), *Rattus norvegicus* (19.4 My; GRCr8), *Cricetulus griseus* and *Mesocricetus auratus* (26.9 My; criGriChoV2 and GCF_017639785.1), *Nannospalax galili* (43.5 My), *Jaculus jaculus* and *Allactaga bullata* (53.5 My), *Dipodomys ordii* (66.3 My; dipOrd1), *Ictidomys tridecemlineatus* (68.7 My; speTri2), *Cavia porcellus* and *Heterocephalus glaber* (70.9 My; cavPor3 and hetGla2), *Oryctolagus cuniculus* (75.4 My; oryCun2), *Homo sapiens* (83.5 My; hg38), *Canis lupus familiaris* (89.5 My; canFam6), *Loxodonta africana* (97.0 My; loxAfr3) and *Monodelphis domestica* (159.2 My; monDom5). Copies were lifted with UCSC liftOver and pairwise chain files ^88,89^ from GRCm39. Where chains exist for GRCm38 only, lift was performed after a lift from GRCm39 to GRCm38 at a minimum match of 0.95. For *N. galili*, *J. jaculus* and *A. bullata*, copies were lifted with halLiftover ^90^ in the Zoonomia alignment of mammals ^91,92^.

Time depths were calculated following methods of Carter *et al*. ^54^. Briefly, a copy is present in a species at threshold *θ* when its interval lifts reciprocally at a minimum match of *θ* and the two lifts overlap by at least 50% of each. A copy is shared at a time point when it is present in at least one assembly of that time point. The time class of a copy is the most distant time point at which it is shared, and its time depth is the divergence time of that time point (0 when no species shares the copy). We used *θ* = 0.50 for the time class and the time depth, and *θ* = 0.95 for the fit of cohort ages. The time depth of a group is the mean over its copies. The number of links between two subfamilies is the step(s) of the shortest path between them in the graph of the pairs that pass the 80-80-80 rule. Spearman correlation between the path length and the absolute difference in time depth was calculated using mesofamilies with at least four subfamilies and at least two different path lengths, compared with 10,000 permutations of the time depths among the subfamilies.

#### Phylogenies and cohorts

Phylogeny within each mesofamily was constructed following a modified method of Chen *et al*. ^59^, optimized for high computational performance at large scale. Specifically, copies were aligned with the regressive mode of T-Coffee v13.46.0 ^93^ (-reg -reg_nseq 1000 -reg_tree parttree) using ProGraphMSA ^94^ as the aligner, which places gaps with reference to a guide tree ^95^. Alignment columns with a base in fewer than 1% of the copies were removed with ClipKIT v2.14.0 ^96^ (-m gappy -g 0.99). Trees were inferred with FastTree v2.2.0 ^97^ (-nt -gtr -gamma -pseudo). Internal branches with a support below 0.80 were collapsed, with their length added to the branches below. On the collapsed tree of a mesofamily with *N* copies, the terminal branches were set to zero, and for each internal branch *e* the length was *b_e_* and the copies below that branch was *n_e_*, the mean distance between two copies over the internal branches was calculated as follow:

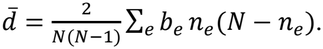

The tree was cut with the max-diameter min-cut procedure of TreeCluster ^55^. The smallest number of branches is cut such that no piece of the tree holds two copies further apart than *d̄*/2. One piece of the tree with at least 10 copies is deemed a cohort. The dominant subfamily of a cohort is the subfamily with the most copies in it. The phylogeny-based age of a cohort is the mean terminal branch length of its copies in substitutions per site on the tree before the collapse; its standard error is the standard deviation of this mean over 200 bootstrap samples of the copies. The pieces of the cut tree form a tree of their own, in which the nearest cohort above a cohort becomes its parent. The phylogenetic tree was rooted at the piece for which the fit below changes the ages least. The ages were then fitted by weighted isotonic regression of log(*a* + 0.0005) under the constraint that a parent is at least as old as each of its children.

#### Expression profiles of LTR loci

Loci with at least one read in at least two libraries were normalized with RUVSeq ^98^ (betweenLaneNormalization, which = “median”). with one factor of unwanted variation from the residuals of an edgeR model ^99^ with the stage as covariate (RUVr, k = 1). Eight stably expressed genes in early embryos were used as controls ^100^. Counts were normalized to transcripts per million (TPM) over genes and repeat loci. A locus is deemed express when it reaches 2 TPM in at least one stage. Each expressed locus took the *z*-score of log_2_(TPM + 10^−6^) over the developmental course, and the expressed LTR loci were grouped by *k*-means clustering (k = 8, 100 starts, seed 123). Each subfamily with at least 50 expressed loci took the share of its loci in each of the eight groups as *z*-scores and further grouped by a second *k*-means (k = 9, 100 starts, seed 123).

#### Reporter construction and validation

The 11 reporter copies were chosen from the loci with at least 2 TPM in one stage and cloned using genomic DNA of C57BL/6J. Using NEBuilder HiFi DNA Assembly, each LTR was placed upstream a promoter-less cassette of CD90.1 (Thy1.1) and mScarlet divided by a P2A self-cleaving peptide. Reporters were integrated by piggyBac system into mESCs that carry a CRISPRa or CRISPRi effector. Zygotes were collected at 0.5 *dpc* and cultured to pronuclear stage. Reporter plasmid at 100 ng/μL in nuclease-free water was microinjected into zygotes using standard apparatus. Embryos were cultured to 4.5 *dpc* and visualized under a widefield microscope every 24 h.

#### CRISPR screens and validation

We used the Top5 halves of mCRISPRa-v2 and mCRISPRi-v2 pools ^56^. On day 1, 1 × 10^8^ mESCs were lentiviral transduced with the sgRNA pool at 1 MOI in the presence of 8 μg/mL polybrene for 24 h to ensure ≥ 500× library coverage. Cells were maintained at ≥ 1 × 10^8^ cells throughout passaging. On day 6, 1 × 10^8^ cells were collected and magnetically sorted using MS column (Miltenyi Biotec, 130-042-201) and CD90.1 MicroBeads (Miltenyi Biotec, 130-121-273) following the manufacturer’s instructions. Unsorted cells were collected as inputs in parallel.

Genomic DNA of inputs was extracted using NucleoSpin Blood XL (TaKaRa, 740950). The DNA was digested with 500 units of SbfI-HF (NEB, R3642) in 3 mL reaction for 2 hours at 37°C, followed by size selection for DNA between 300 to 700 bp using SPRI beads produced in-house. Sorted cells were pelleted down and digested in 300 μL ProK buffer (1× SSC buffer, 20 mM Tris-HCl pH 7.9, 1 mM EDTA, 1% w/v SDS, and 0.2 mg/mL proteinase K) for 2 h with vigorous shaking at 55°C, phenol-chloroform extracted twice, precipitated by ice-cold ethanol with 2 μL of GlycoBlue coprecipitant (Invitrogen, AM9516), and dissolved in 50 μL of 10 mM Tris-HCl pH 8.0.

Library construction was performed by targeted amplification of sgRNA-encoding sequence using NEBNext Ultra II Q5 Master Mix (NEB, M0544). PCR reactions of 2.5 μg DNA and 50 pmol of each primer per 50 μL reaction was assembled and scaled up until all DNA was used. PCR was performed with thermocycling conditions of initial denaturation at 98°C for 30 s, 22 cycles of denaturation at 98°C for 10 s and anneal/extension at 65°C for 75 s, and final extension at 65°C for 5 min. 2 μL of the reaction was run on a 2% agarose gel after PCR and cycles were added by increment of 2 until a clear but not necessarily strong band of 320 bp is visible. The PCR products were dual size selected for DNA fragments between 150 to 400 bp using SPRI beads produced in-house and eluted in 25 μL low TE buffer (10 mM Tris-HCl pH 8.0, 0.1 mM EDTA) and sequenced on Illumina platforms to generate an average of ≥ 500 paired-end 150 bp reads per guide.

Guides were first counted without normalization. Guides of genes below 5 TPM across preimplantation stages were removed from the count table before median scale normalization with MAGeCK v0.5.9.4 ^57^. A scaled count greater than 100 was compared to the second highest value among replicates and capped to 20-fold of it if exceeded. The sorted samples were compared with the inputs by mageck test (--norm-method median --gene-lfc-method alphamean --sort-criteria pos --adjust-method fdr). For each gene, the enrichment score is *s* = −log_10_*R*^+^ when *R*^+^ ≤ *R*^−^, and *s* = +log_10_*R*^−^ when *R*^+^ > *R*^−^. Published regulators of MERVL were collected as a list of 7 activators and 9 repressors.

#### Gene set enrichment analysis

Transcription factors (GO:0003700) and chromatin organization genes (GO:0006325) were taken from org.Mm.eg.db 3.22.0 ^58^. The seven stage sets are defined by *k*-means clustering (k = 7, 100 starts, seed 123) of gene expression *z*-scores over preimplantation stages. For a gene set of *n*_1_ members in a screen of *n*_1_ + *n*_0_ targets, *a* is the area under the ROC curve, a *z*-score was calculated as follow:

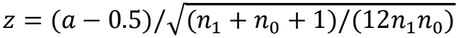

The correlation of a gene set with the age of the reporter cohort is the Spearman correlation of its *z* with the time depth of the cohort over the 11 screens. The *p* value of a gene set was calculated as the mean over the 11 screens against 10,000 random gene sets of the same size.

#### Stage window and stage match

The window of a reporter is the set of stage groups in which its copy reaches at least half of its largest mean normalised count; for the two reporters whose copy has no stage call, the window is the stage of the reporter sheet (4-cell for RLTR10C, and the three oocyte groups for RLTR45). A gene above the expression floor is in-stage when its mean level over the window is at least half of its largest level over the ten stage groups, and it is a lead gene when it is not in-stage and reaches at least half of its largest level in the stage group immediately before the window. For the activation screens the first group of genes is the in-stage genes together with the lead genes, and the second group is the rest; the two groups divide the kept targets. Of the 19,740 library genes with an expression row, 10,854 lie above the floor of 5 TPM and enter this division. The fold enrichment of a group is *F* = (*k*_set_/*n*_set_)/(*k*_all_/*n*_all_), where *k* counts targets in the top tenth of the ranking (Methods, above) and *n* counts all targets of the group or all kept targets. The null distribution of *F* comes from 20,000 random splits of the same genes into two groups of the same sizes (seed 20261202), and the *P* value is one-sided and is not corrected over the 11 reporters. The same test was run on the matched ranking of each screen.

## Declaration of Generative AI and AI-Assisted Technologies in the Writing Process

During the preparation of this work the authors used Claude Code (Anthropic, San Francisco, California) to write the analysis and figure code. After using this tool, the authors reviewed and edited the content as needed and take full responsibility for the content of the published article.

---

**Figure S1.**
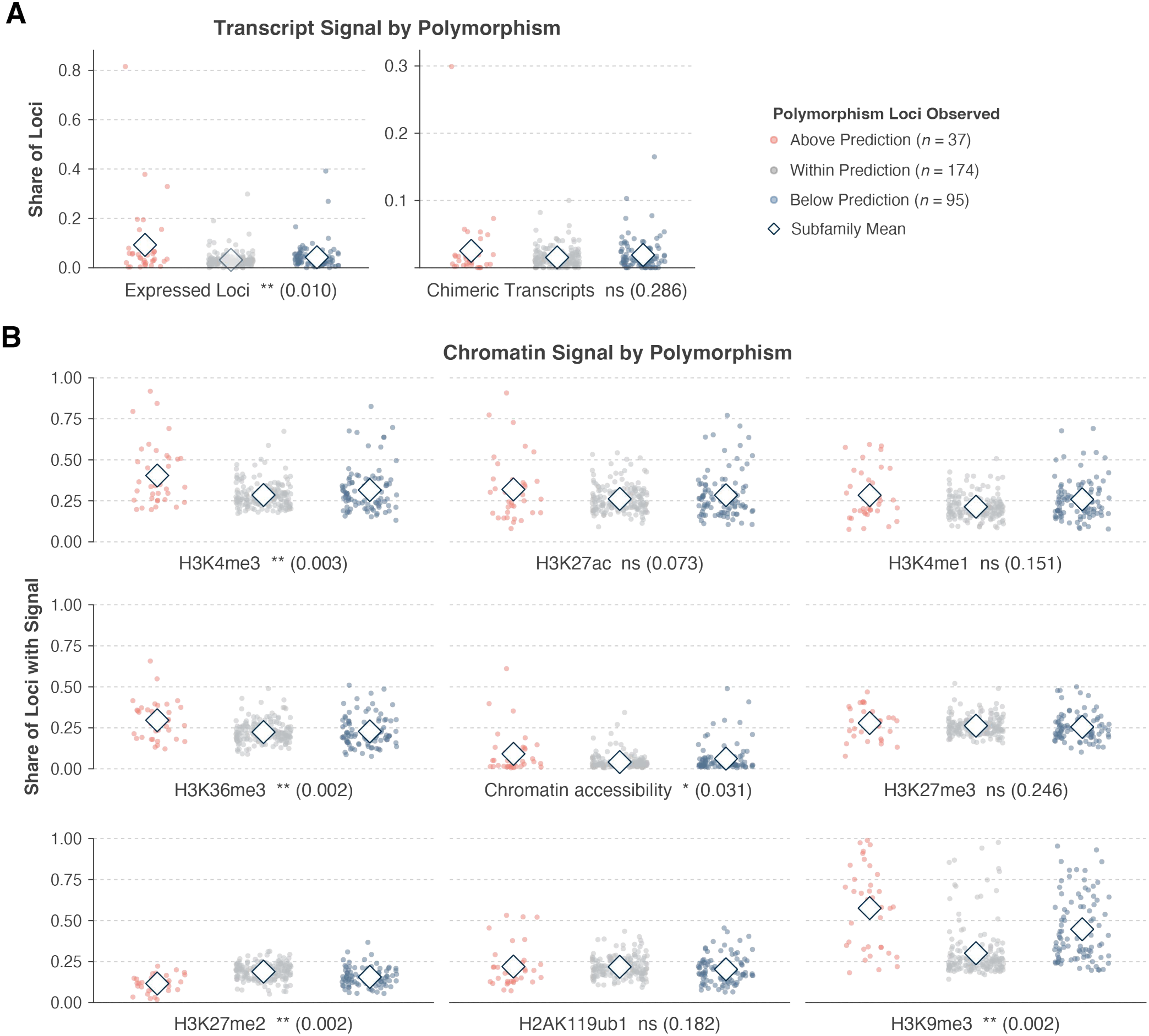
**(A)** Share of the copies of a subfamily that are expressed, and that carry a chimeric transcript. **(B)** Share of the copies of a subfamily that carry chromatin signals.

**Figure S2.**
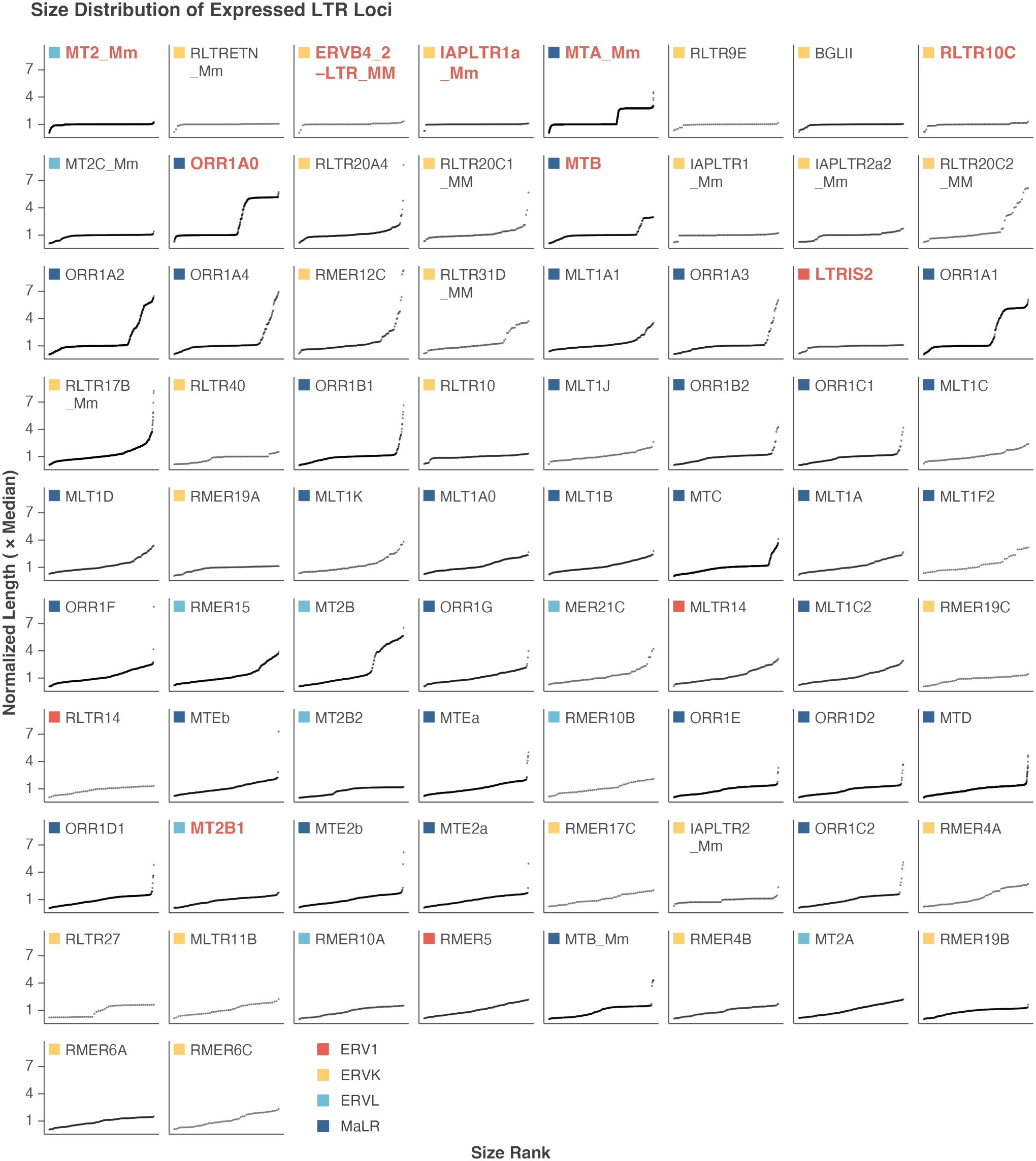
Length of the expressed loci of 74 LTR subfamilies. Each panel is one solo-LTR subfamily with at least 50 loci expressed in oocytes or preimplantation embryos. Each point is one expressed locus.

**Figure S3.**
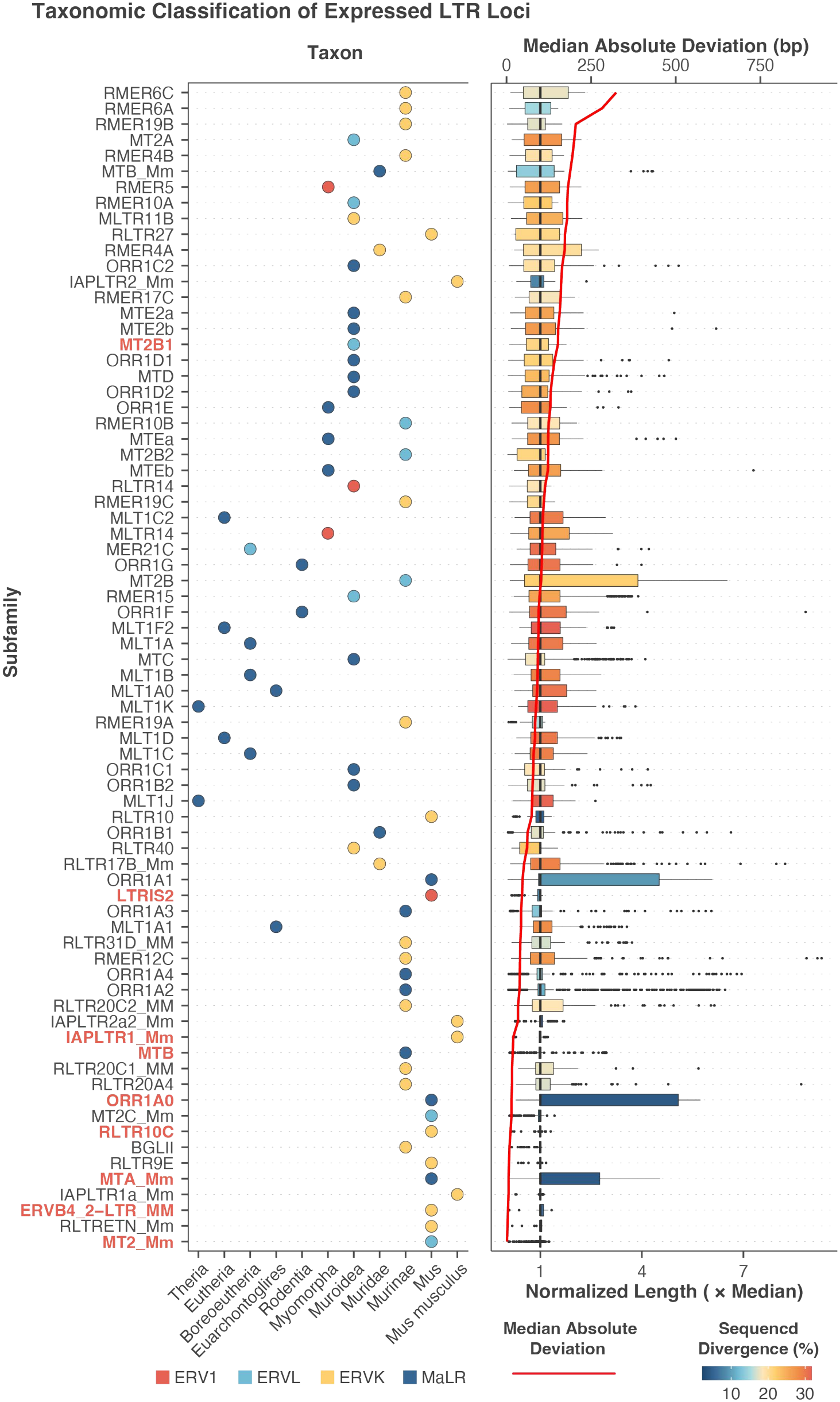
Clade, length variation and divergence of the LTR subfamilies with expressed loci. Left: Dfam clade of the subfamily. Right: length of the expressed loci divided by the median length of the subfamily.

**Figure S4.**
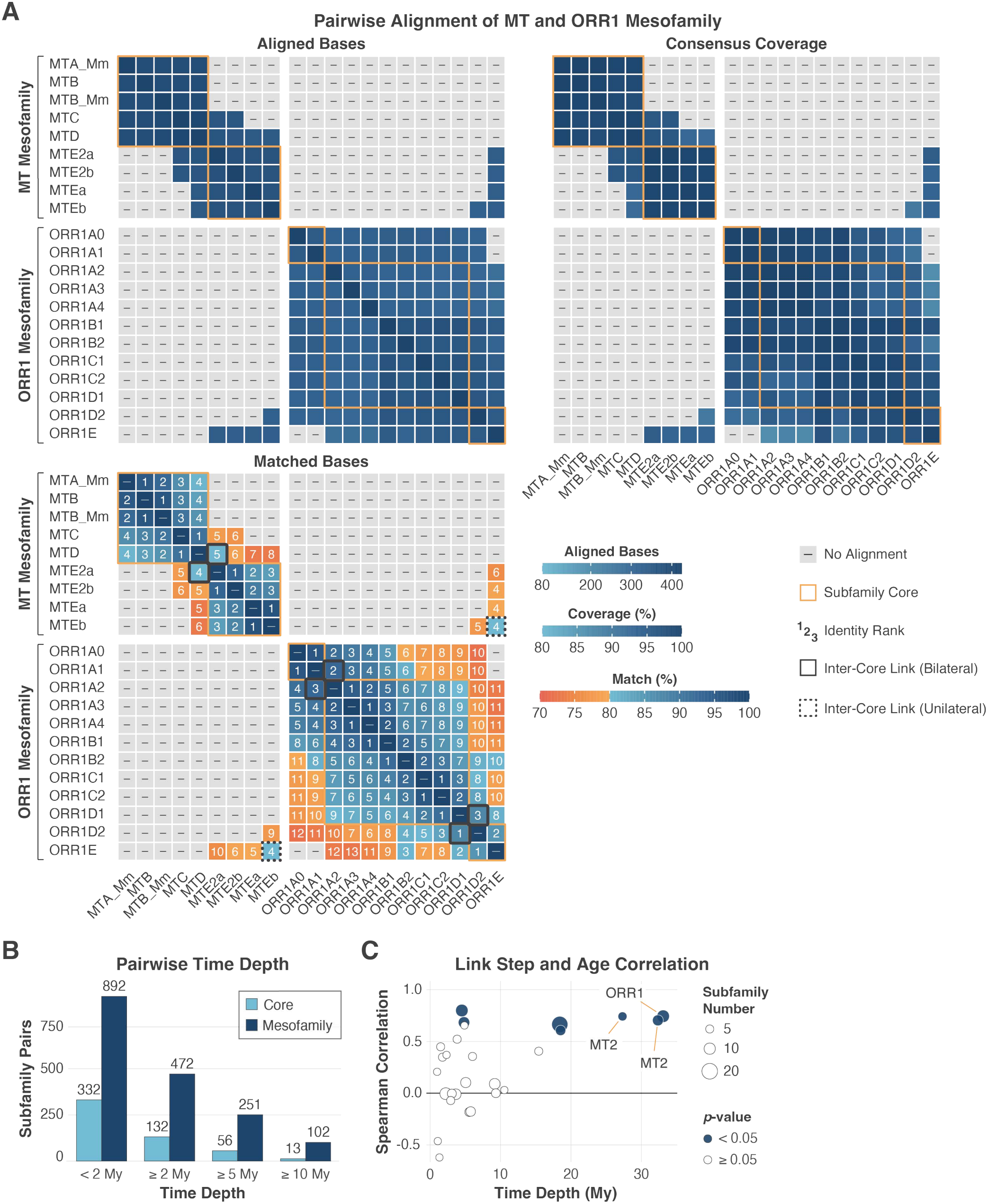
**(A)** The three conditions of the 80-80-80 rule for the 210 pairs of the 21 subfamilies of the MT and ORR1 mesofamilies, drawn as in Figure 2C. Identity below 80% is in orange to red. Solid box, a pair of subfamilies in two cores that select each other; dotted box, a selection that is not returned. **(B)** Number of subfamily pairs within one core (light blue; 332 pairs) and within one mesofamily (dark blue; 892 pairs) by their difference in time depth. **(C)** Spearman correlation between the number of links on the shortest path between two subfamilies and their difference in time depth, against the range of time depth of the mesofamily. Filled points, *p* < 0.05 (10,000 permutations of the time depths among the subfamilies; one-sided).

**Figure S5.**
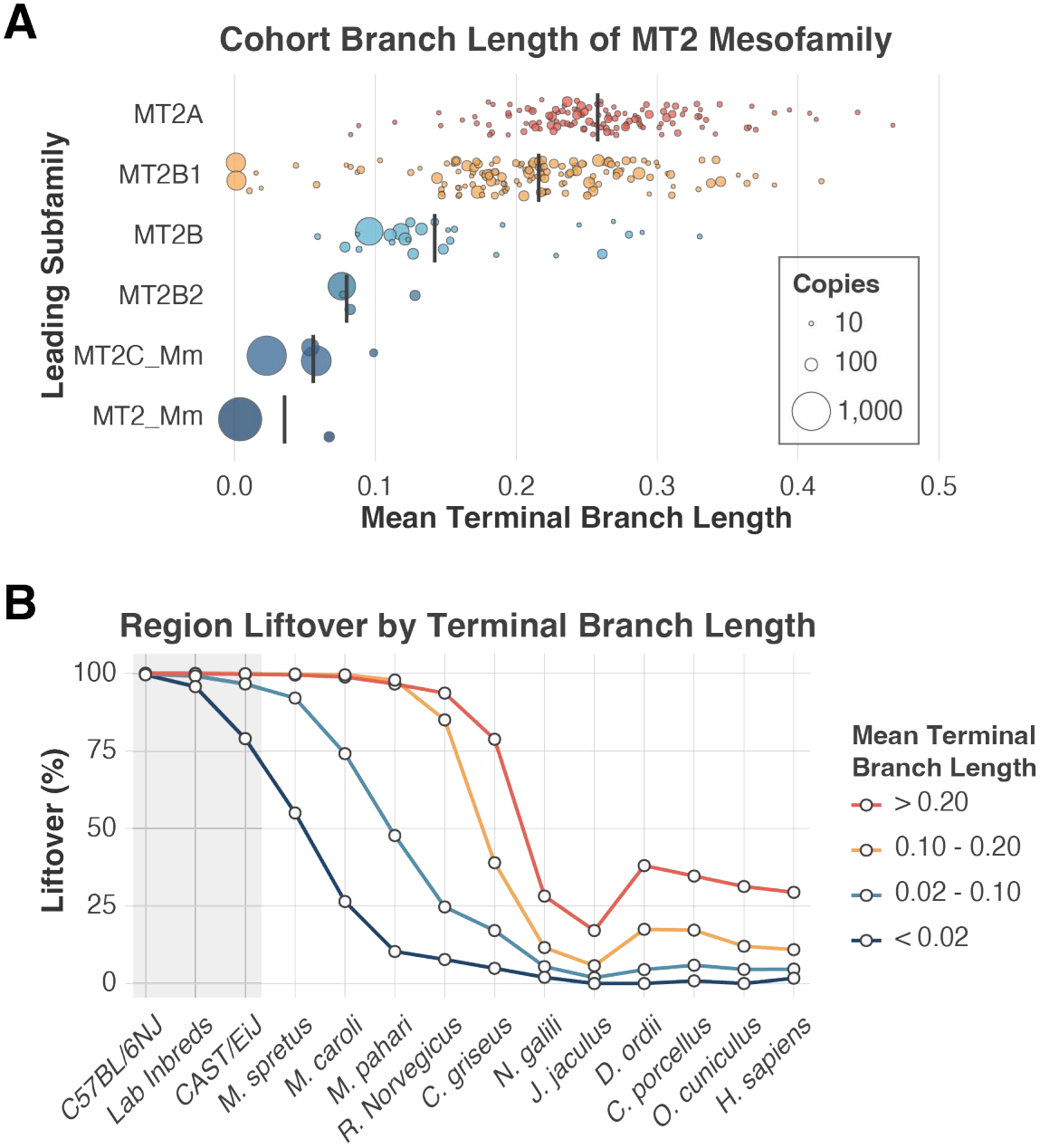
**(A)** Mean terminal branch length of the 306 cohorts of MT2 by the subfamily. **(B)** Share of the loci that are present with the two flanks adjacent.

**Figure S6.**
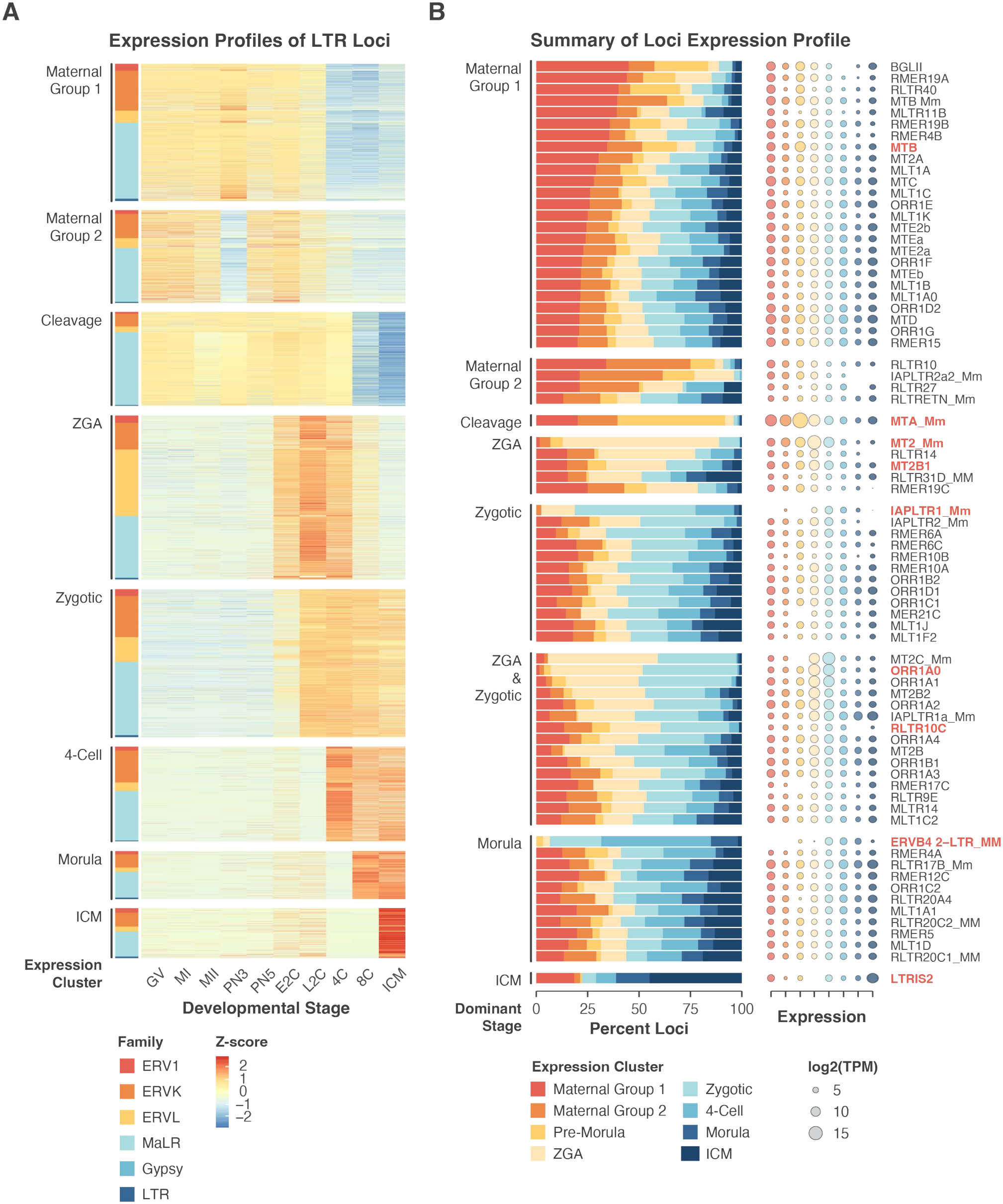
**(A)** Expression *z*-score of 32,162 LTR loci during preimplantation development. Rows are grouped by k-means into eight clusters, with the name of each group at the left; within a group, rows are ordered by family. **(B)** LTR subfamilies with at least 50 expressed loci. Bars, the share of the expressed loci of the subfamily in each of the eight profiles of (A). Red names, the subfamilies of the reporter copies; the subfamily of the RLTR45 reporter has 43 expressed loci and is not shown.

**Figure S7.**
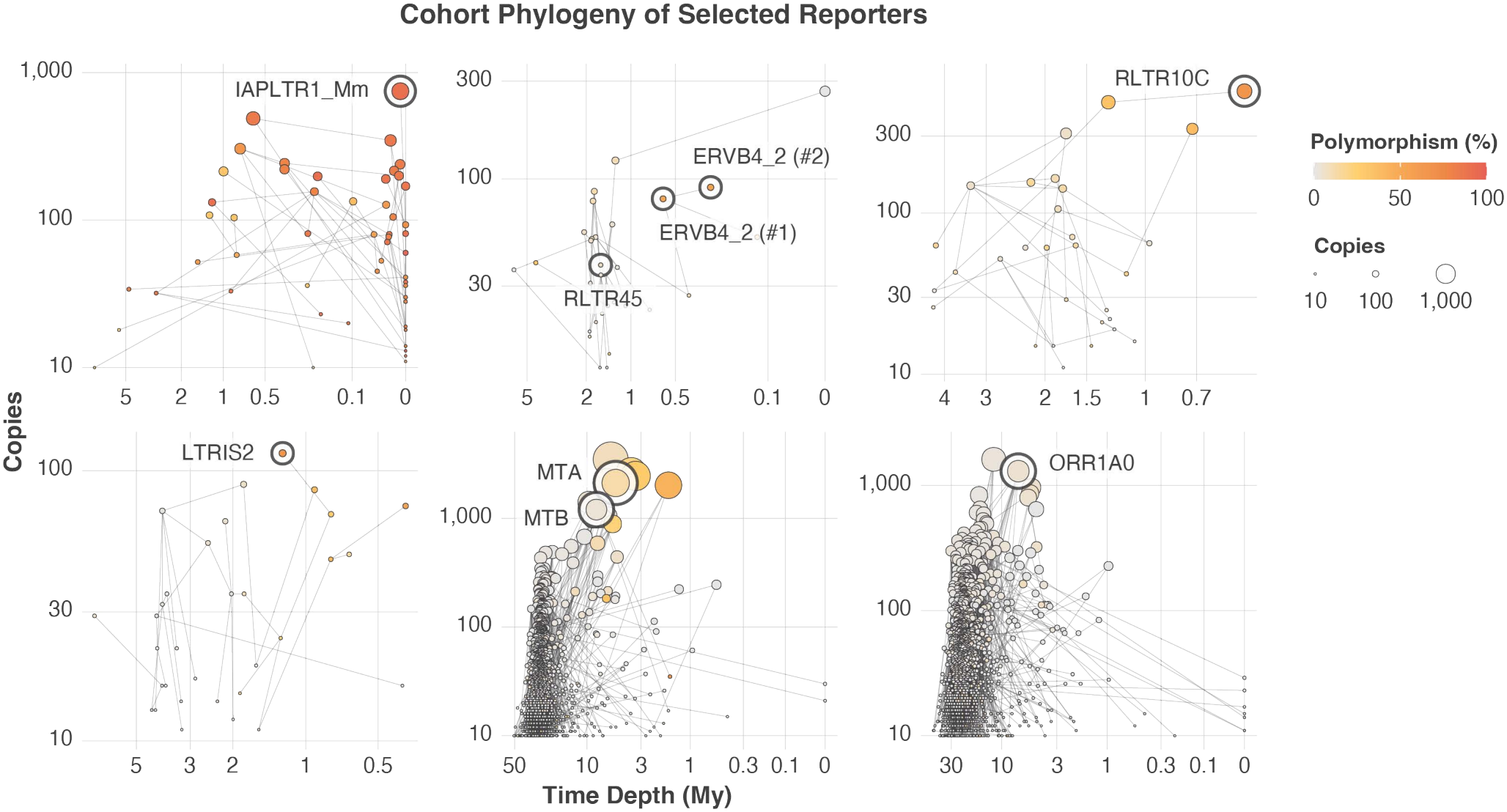
Phylogeny of the six mesofamilies with a reporter other than MT2.

## References

1. Liu, J., Li, Q., Hu, Y., Yu, Y., Zheng, K., Li, D., Qin, L., and Yu, X. (2024). The complete telomere-to-telomere sequence of a mouse genome. Science 386, 1141–1146.

2. Stocking, C., and Kozak, C. (2008). Endogenous retroviruses: Murine endogenous retroviruses. Cellular and molecular life sciences 65, 3383–3398.

3. Mager, D., and Stoye, J. (2015). Mammalian endogenous retroviruses. Microbiol. Spectr. 3. MDNA3-0009-2014.

4. Smit, A.F. (1993). Identification of a new, abundant superfamily of mammalian LTR-transposons. Nucleic acids research 21, 1863–1872.

5. Franke, V., Ganesh, S., Karlic, R., Malik, R., Pasulka, J., Horvat, F., Kuzman, M., Fulka, H., Cernohorska, M., and Urbanova, J. (2017). Long terminal repeats power evolution of genes and gene expression programs in mammalian oocytes and zygotes. Genome research 27, 1384–1394.

6. Svoboda, P., Stein, P., Anger, M., Bernstein, E., Hannon, G.J., and Schultz, R.M. (2004). RNAi and expression of retrotransposons MuERV-L and IAP in preimplantation mouse embryos. Developmental biology 269, 276–285.

7. Peaston, A.E., Evsikov, A.V., Graber, J.H., De Vries, W.N., Holbrook, A.E., Solter, D., and Knowles, B.B. (2004). Retrotransposons regulate host genes in mouse oocytes and preimplantation embryos. Developmental cell 7, 597–606.

8. Kigami, D., Minami, N., Takayama, H., and Imai, H. (2003). MuERV-L is one of the earliest transcribed genes in mouse one-cell embryos. Biology of reproduction 68, 651–654.

9. Macfarlan, T.S., Gifford, W.D., Driscoll, S., Lettieri, K., Rowe, H.M., Bonanomi, D., Firth, A., Singer, O., Trono, D., and Pfaff, S.L. (2012). Embryonic stem cell potency fluctuates with endogenous retrovirus activity. Nature 487, 57–63.

10. Rodriguez-Terrones, D., Gaume, X., Ishiuchi, T., Weiss, A., Kopp, A., Kruse, K., Penning, A., Vaquerizas, J.M., Brino, L., and Torres-Padilla, M.-E. (2018). A molecular roadmap for the emergence of early-embryonic-like cells in culture. Nature genetics 50, 106–119.

11. Rowe, H.M., Jakobsson, J., Mesnard, D., Rougemont, J., Reynard, S., Aktas, T., Maillard, P.V., Layard-Liesching, H., Verp, S., and Marquis, J. (2010). KAP1 controls endogenous retroviruses in embryonic stem cells. Nature 463, 237–240.

12. Matsui, T., Leung, D., Miyashita, H., Maksakova, I.A., Miyachi, H., Kimura, H., Tachibana, M., Lorincz, M.C., and Shinkai, Y. (2010). Proviral silencing in embryonic stem cells requires the histone methyltransferase ESET. Nature 464, 927–931.

13. Liu, S., Brind’Amour, J., Karimi, M.M., Shirane, K., Bogutz, A., Lefebvre, L., Sasaki, H., Shinkai, Y., and Lorincz, M.C. (2014). Setdb1 is required for germline development and silencing of H3K9me3-marked endogenous retroviruses in primordial germ cells. Genes & development 28, 2041–2055.

14. Maksakova, I.A., Thompson, P.J., Goyal, P., Jones, S.J., Singh, P.B., Karimi, M.M., and Lorincz, M.C. (2013). Distinct roles of KAP1, HP1 and G9a/GLP in silencing of the two-cell-specific retrotransposon MERVL in mouse ES cells. Epigenetics & chromatin 6, 15.

15. Hendrickson, P.G., Doráis, J.A., Grow, E.J., Whiddon, J.L., Lim, J.-W., Wike, C.L., Weaver, B.D., Pflueger, C., Emery, B.R., and Wilcox, A.L. (2017). Conserved roles of mouse DUX and human DUX4 in activating cleavage-stage genes and MERVL/HERVL retrotransposons. Nature genetics 49, 925–934.

16. De Iaco, A., Planet, E., Coluccio, A., Verp, S., Duc, J., and Trono, D. (2017). DUX-family transcription factors regulate zygotic genome activation in placental mammals. Nature genetics 49, 941–945.

17. Whiddon, J.L., Langford, A.T., Wong, C.-J., Zhong, J.W., and Tapscott, S.J. (2017). Conservation and innovation in the DUX4-family gene network. Nature genetics 49, 935–940.

18. Ji, S., Chen, F., Stein, P., Wang, J., Zhou, Z., Wang, L., Zhao, Q., Lin, Z., Liu, B., and Xu, K. (2023). OBOX regulates mouse zygotic genome activation and early development. Nature 620, 1047–1053.

19. Guo, Y., Kitano, T., Inoue, K., Murano, K., Hirose, M., Li, T.D., Sakashita, A., Ishizu, H., Ogonuki, N., and Matoba, S. (2024). Obox4 promotes zygotic genome activation upon loss of Dux. Elife 13, e95856.

20. Eckersley-Maslin, M., Alda-Catalinas, C., Blotenburg, M., Kreibich, E., Krueger, C., and Reik, W. (2019). Dppa2 and Dppa4 directly regulate the Dux-driven zygotic transcriptional program. Genes & development 33, 194–208.

21. De Iaco, A., Coudray, A., Duc, J., and Trono, D. (2019). DPPA2 and DPPA4 are necessary to establish a 2C-like state in mouse embryonic stem cells. EMBO reports 20, EMBR201847382.

22. Hu, Z., Tan, D.E.K., Chia, G., Tan, H., Leong, H.F., Chen, B.J., Lau, M.S., Tan, K.Y.S., Bi, X., and Yang, D. (2020). Maternal factor NELFA drives a 2C-like state in mouse embryonic stem cells. Nature cell biology 22, 175–186.

23. Zhang, W., Chen, F., Chen, R., Xie, D., Yang, J., Zhao, X., Guo, R., Zhang, Y., Shen, Y., and Göke, J. (2019). Zscan4c activates endogenous retrovirus MERVL and cleavage embryo genes. Nucleic acids research 47, 8485–8501.

24. Ishiuchi, T., Enriquez-Gasca, R., Mizutani, E., Bošković, A., Ziegler-Birling, C., Rodriguez-Terrones, D., Wakayama, T., Vaquerizas, J.M., and Torres-Padilla, M.-E. (2015). Early embryonic-like cells are induced by downregulating replication-dependent chromatin assembly. Nature structural & molecular biology 22, 662–671.

25. Macfarlan, T.S., Gifford, W.D., Agarwal, S., Driscoll, S., Lettieri, K., Wang, J., Andrews, S.E., Franco, L., Rosenfeld, M.G., and Ren, B. (2011). Endogenous retroviruses and neighboring genes are coordinately repressed by LSD1/KDM1A. Genes & development 25, 594–607.

26. Yang, F., Huang, X., Zang, R., Chen, J., Fidalgo, M., Sanchez-Priego, C., Yang, J., Caichen, A., Ma, F., and Macfarlan, T. (2020). DUX-miR-344-ZMYM2-mediated activation of MERVL LTRs induces a totipotent 2C-like state. Cell stem cell 26, 234–250. e237.

27. Storer, J., Hubley, R., Rosen, J., Wheeler, T.J., and Smit, A.F. (2021). The Dfam community resource of transposable element families, sequence models, and genome annotations. Mobile DNA 12, 2.

28. Bao, W., Kojima, K.K., and Kohany, O. (2015). Repbase Update, a database of repetitive elements in eukaryotic genomes. Mobile Dna 6, 11.

29. Nellåker, C., Keane, T.M., Yalcin, B., Wong, K., Agam, A., Belgard, T.G., Flint, J., Adams, D.J., Frankel, W.N., and Ponting, C.P. (2012). The genomic landscape shaped by selection on transposable elements across 18 mouse strains. Genome biology 13, R45.

30. Ferraj, A., Audano, P.A., Balachandran, P., Czechanski, A., Flores, J.I., Radecki, A.A., Mosur, V., Gordon, D.S., Walawalkar, I.A., and Eichler, E.E. (2023). Resolution of structural variation in diverse mouse genomes reveals chromatin remodeling due to transposable elements. Cell Genomics 3.

31. Gagnier, L., Belancio, V.P., and Mager, D.L. (2019). Mouse germ line mutations due to retrotransposon insertions. Mobile DNA 10, 15.

32. Keane, T.M., Goodstadt, L., Danecek, P., White, M.A., Wong, K., Yalcin, B., Heger, A., Agam, A., Slater, G., and Goodson, M. (2011). Mouse genomic variation and its effect on phenotypes and gene regulation. Nature 477, 289–294.

33. Lilue, J., Doran, A.G., Fiddes, I.T., Abrudan, M., Armstrong, J., Bennett, R., Chow, W., Collins, J., Collins, S., and Czechanski, A. (2018). Sixteen diverse laboratory mouse reference genomes define strain-specific haplotypes and novel functional loci. Nature genetics 50, 1574–1583.

34. Ribet, D., Harper, F., Dupressoir, A., Dewannieux, M., Pierron, G., and Heidmann, T. (2008). An infectious progenitor for the murine IAP retrotransposon: emergence of an intracellular genetic parasite from an ancient retrovirus. Genome research 18, 597–609.

35. Dewannieux, M., and Heidmann, T. (2013). Endogenous retroviruses: acquisition, amplification and taming of genome invaders. Current opinion in virology 3, 646–656.

36. Jacobs, F.M., Greenberg, D., Nguyen, N., Haeussler, M., Ewing, A.D., Katzman, S., Paten, B., Salama, S.R., and Haussler, D. (2014). An evolutionary arms race between KRAB zinc-finger genes ZNF91/93 and SVA/L1 retrotransposons. Nature 516, 242–245.

37. Imbeault, M., Helleboid, P.-Y., and Trono, D. (2017). KRAB zinc-finger proteins contribute to the evolution of gene regulatory networks. Nature 543, 550–554.

38. Wolf, G., de Iaco, A., Sun, M.-A., Bruno, M., Tinkham, M., Hoang, D., Mitra, A., Ralls, S., Trono, D., and Macfarlan, T.S. (2020). KRAB-zinc finger protein gene expansion in response to active retrotransposons in the murine lineage. Elife 9, e56337.

39. Chuong, E.B., Elde, N.C., and Feschotte, C. (2017). Regulatory activities of transposable elements: from conflicts to benefits. Nature Reviews Genetics 18, 71–86.

40. Sundaram, V., and Wysocka, J. (2020). Transposable elements as a potent source of diverse cis-regulatory sequences in mammalian genomes. Philosophical Transactions of the Royal Society B: Biological Sciences 375, 20190347.

41. Fueyo, R., Judd, J., Feschotte, C., and Wysocka, J. (2022). Roles of transposable elements in the regulation of mammalian transcription. Nature reviews Molecular cell biology 23, 481–497.

42. Modzelewski, A.J., Gan Chong, J., Wang, T., and He, L. (2022). Mammalian genome innovation through transposon domestication. Nature cell biology 24, 1332–1340.

43. Kunarso, G., Chia, N.-Y., Jeyakani, J., Hwang, C., Lu, X., Chan, Y.-S., Ng, H.-H., and Bourque, G. (2010). Transposable elements have rewired the core regulatory network of human embryonic stem cells. Nature genetics 42, 631–634.

44. Bourque, G., Leong, B., Vega, V.B., Chen, X., Lee, Y.L., Srinivasan, K.G., Chew, J.-L., Ruan, Y., Wei, C.-L., and Ng, H.H. (2008). Evolution of the mammalian transcription factor binding repertoire via transposable elements. Genome research 18, 1752–1762.

45. Brookfield, J.F. (2005). The ecology of the genome—mobile DNA elements and their hosts. Nature Reviews Genetics 6, 128–136.

46. Venner, S., Feschotte, C., and Biemont, C. (2009). Dynamics of transposable elements: towards a community ecology of the genome. Trends in Genetics 25, 317–323.

47. Le Rouzic, A., Dupas, S., and Capy, P. (2007). Genome ecosystem and transposable elements species. Gene 390, 214–220.

48. Tarailo-Graovac, M., and Chen, N. (2009). Using RepeatMasker to identify repetitive elements in genomic sequences. Current protocols in bioinformatics 25, 4.10. 11–14.10.14.

49. Hubley, R., Finn, R.D., Clements, J., Eddy, S.R., Jones, T.A., Bao, W., Smit, A.F., and Wheeler, T.J. (2016). The Dfam database of repetitive DNA families. Nucleic acids research 44, D81–D89.

50. Kimura, M. (1980). A simple method for estimating evolutionary rates of base substitutions through comparative studies of nucleotide sequences. Journal of molecular evolution 16, 111–120.

51. Kendall, D.G. (1948). On the generalized” birth-and-death” process. The annals of mathematical statistics, 1-15.

52. Kumar, S., Suleski, M., Craig, J.M., Kasprowicz, A.E., Sanderford, M., Li, M., Stecher, G., and Hedges, S.B. (2022). TimeTree 5: an expanded resource for species divergence times. Molecular biology and evolution 39, msac174.

53. Seberg, O., and Petersen, G. (2009). A unified classification system for eukaryotic transposable elements should reflect their phylogeny. Nature Reviews Genetics 10, NA-NA.

54. Carter, T.A., Singh, M., Dumbović, G., Chobirko, J.D., Rinn, J.L., and Feschotte, C. (2022). Mosaic cis-regulatory evolution drives transcriptional partitioning of HERVH endogenous retrovirus in the human embryo. Elife 11, e76257.

55. Balaban, M., Moshiri, N., Mai, U., Jia, X., and Mirarab, S. (2019). TreeCluster: Clustering biological sequences using phylogenetic trees. PloS one 14, e0221068.

56. Horlbeck, M.A., Gilbert, L.A., Villalta, J.E., Adamson, B., Pak, R.A., Chen, Y., Fields, A.P., Park, C.Y., Corn, J.E., and Kampmann, M. (2016). Compact and highly active next-generation libraries for CRISPR-mediated gene repression and activation. elife 5, e19760.

57. Li, W., Xu, H., Xiao, T., Cong, L., Love, M.I., Zhang, F., Irizarry, R.A., Liu, J.S., Brown, M., and Liu, X.S. (2014). MAGeCK enables robust identification of essential genes from genome-scale CRISPR/Cas9 knockout screens. Genome biology 15, 554.

58. Aleksander, S.A., Balhoff, J., Carbon, S., Cherry, J.M., Drabkin, H.J., Ebert, D., Feuermann, M., Gaudet, P., and Harris, N.L. (2023). The gene ontology knowledgebase in 2023. Genetics 224, iyad031.

59. Chen, X., Zhang, Z., Yan, Y., Goubert, C., Bourque, G., and Inoue, F. (2025). A phylogenetic approach uncovers cryptic endogenous retrovirus subfamilies in the primate lineage. Science Advances 11, eads9164.

60. Karimi, M.M., Goyal, P., Maksakova, I.A., Bilenky, M., Leung, D., Tang, J.X., Shinkai, Y., Mager, D.L., Jones, S., and Hirst, M. (2011). DNA methylation and SETDB1/H3K9me3 regulate predominantly distinct sets of genes, retroelements, and chimeric transcripts in mESCs. Cell stem cell 8, 676–687.

61. Wu, K., Liu, H., Wang, Y., He, J., Xu, S., Chen, Y., Kuang, J., Liu, J., Guo, L., and Li, D. (2020). SETDB1-mediated cell fate transition between 2C-like and pluripotent states. Cell reports 30, 25–36. e26.

62. Bailly-Bechet, M., Haudry, A., and Lerat, E. (2014). “One code to find them all”: a perl tool to conveniently parse RepeatMasker output files. Mobile DNA 5, 13.

63. de Koning, A.J., Gu, W., Castoe, T.A., Batzer, M.A., and Pollock, D.D. (2011). Repetitive elements may comprise over two-thirds of the human genome. PLoS genetics 7, e1002384.

64. Spiegelhalter, D.J. (2005). Funnel plots for comparing institutional performance. Statistics in medicine 24, 1185–1202.

65. Benjamini, Y., and Hochberg, Y. (1995). Controlling the false discovery rate: a practical and powerful approach to multiple testing. Journal of the Royal statistical society: series B (Methodological) 57, 289–300.

66. Wang, C., Liu, X., Gao, Y., Yang, L., Li, C., Liu, W., Chen, C., Kou, X., Zhao, Y., and Chen, J. (2018). Reprogramming of H3K9me3-dependent heterochromatin during mammalian embryo development. Nature cell biology 20, 620–631.

67. Zhang, B., Zheng, H., Huang, B., Li, W., Xiang, Y., Peng, X., Ming, J., Wu, X., Zhang, Y., and Xu, Q. (2016). Allelic reprogramming of the histone modification H3K4me3 in early mammalian development. Nature 537, 553–557.

68. Liu, X., Wang, C., Liu, W., Li, J., Li, C., Kou, X., Chen, J., Zhao, Y., Gao, H., and Wang, H. (2016). Distinct features of H3K4me3 and H3K27me3 chromatin domains in pre-implantation embryos. Nature 537, 558–562.

69. Wang, M., Chen, Z., and Zhang, Y. (2022). CBP/p300 and HDAC activities regulate H3K27 acetylation dynamics and zygotic genome activation in mouse preimplantation embryos. The EMBO journal 41, EMBJ2022112012.

70. Dahl, J.A., Jung, I., Aanes, H., Greggains, G.D., Manaf, A., Lerdrup, M., Li, G., Kuan, S., Li, B., and Lee, A.Y. (2016). Broad histone H3K4me3 domains in mouse oocytes modulate maternal-to-zygotic transition. Nature 537, 548–552.

71. Zheng, H., Huang, B., Zhang, B., Xiang, Y., Du, Z., Xu, Q., Li, Y., Wang, Q., Ma, J., and Peng, X. (2016). Resetting epigenetic memory by reprogramming of histone modifications in mammals. Molecular cell 63, 1066–1079.

72. Matsuwaka, M., Kumon, M., and Inoue, A. (2025). H3K27 dimethylation dynamics reveal stepwise establishment of facultative heterochromatin in early mouse embryos. Nature Cell Biology 27, 28–38.

73. Xu, Q., Xiang, Y., Wang, Q., Wang, L., Brind’Amour, J., Bogutz, A.B., Zhang, Y., Zhang, B., Yu, G., and Xia, W. (2019). SETD2 regulates the maternal epigenome, genomic imprinting and embryonic development. Nature genetics 51, 844–856.

74. Mei, H., Kozuka, C., Hayashi, R., Kumon, M., Koseki, H., and Inoue, A. (2021). H2AK119ub1 guides maternal inheritance and zygotic deposition of H3K27me3 in mouse embryos. Nature genetics 53, 539–550.

75. Wu, J., Huang, B., Chen, H., Yin, Q., Liu, Y., Xiang, Y., Zhang, B., Liu, B., Wang, Q., and Xia, W. (2016). The landscape of accessible chromatin in mammalian preimplantation embryos. Nature 534, 652–657.

76. Chen, S., Zhou, Y., Chen, Y., and Gu, J. (2018). fastp: an ultra-fast all-in-one FASTQ preprocessor. Bioinformatics 34, i884–i890.

77. Langmead, B., and Salzberg, S.L. (2012). Fast gapped-read alignment with Bowtie 2. Nature methods 9, 357–359.

78. Morrissey, A., Shi, J., James, D.Q., and Mahony, S. (2024). Accurate allocation of multimapped reads enables regulatory element analysis at repeats. Genome research 34, 937–951.

79. Liao, Y., Smyth, G.K., and Shi, W. (2014). featureCounts: an efficient general purpose program for assigning sequence reads to genomic features. Bioinformatics 30, 923–930.

80. Oomen, M.E., Rodriguez-Terrones, D., Kurome, M., Zakhartchenko, V., Mottes, L., Simmet, K., Noll, C., Nakatani, T., Mourra-Diaz, C.M., and Aksoy, I. (2025). An atlas of transcription initiation reveals regulatory principles of gene and transposable element expression in early mammalian development. Cell 188, 1156–1174. e1120.

81. Xiong, Z., Xu, K., Lin, Z., Kong, F., Wang, Q., Quan, Y., Sha, Q.-q., Li, F., Zou, Z., and Liu, L. (2022). Ultrasensitive Ribo-seq reveals translational landscapes during mammalian oocyte-to-embryo transition and pre-implantation development. Nature cell biology 24, 968–980.

82. Dobin, A., Davis, C.A., Schlesinger, F., Drenkow, J., Zaleski, C., Jha, S., Batut, P., Chaisson, M., and Gingeras, T.R. (2013). STAR: ultrafast universal RNA-seq aligner. Bioinformatics 29, 15–21.

83. Mudge, J.M., Carbonell-Sala, S., Diekhans, M., Martinez, J.G., Hunt, T., Jungreis, I., Loveland, J.E., Arnan, C., Barnes, I., and Bennett, R. (2025). GENCODE 2025: reference gene annotation for human and mouse. Nucleic acids research 53, D966–D975.

84. Jin, Y., Tam, O.H., Paniagua, E., and Hammell, M. (2015). TEtranscripts: a package for including transposable elements in differential expression analysis of RNA-seq datasets. Bioinformatics 31, 3593–3599.

85. Pertea, M., Pertea, G.M., Antonescu, C.M., Chang, T.-C., Mendell, J.T., and Salzberg, S.L. (2015). StringTie enables improved reconstruction of a transcriptome from RNA-seq reads. Nature biotechnology 33, 290–295.

86. Niknafs, Y.S., Pandian, B., Iyer, H.K., Chinnaiyan, A.M., and Iyer, M.K. (2017). TACO produces robust multisample transcriptome assemblies from RNA-seq. Nature methods 14, 68–70.

87. Aboyoun, P., Gentleman, R., and Pages, H. (2025). pwalign: Perform pairwise sequence alignments. Bioconductor 10, B9.

88. Kent, W.J., Baertsch, R., Hinrichs, A., Miller, W., and Haussler, D. (2003). Evolution’s cauldron: duplication, deletion, and rearrangement in the mouse and human genomes. Proceedings of the National Academy of Sciences 100, 11484–11489.

89. Perez, G., Barber, G.P., Benet-Pages, A., Casper, J., Clawson, H., Diekhans, M., Fischer, C., Gonzalez, J.N., Hinrichs, A.S., and Lee, C.M. (2025). The UCSC genome browser database: 2025 update. Nucleic acids research 53, D1243–D1249.

90. Hickey, G., Paten, B., Earl, D., Zerbino, D., and Haussler, D. (2013). HAL: a hierarchical format for storing and analyzing multiple genome alignments. Bioinformatics 29, 1341–1342.

91. A comparative genomics multitool for scientific discovery and conservation. (2020). Nature 587, 240–245.

92. Armstrong, J., Hickey, G., Diekhans, M., Fiddes, I.T., Novak, A.M., Deran, A., Fang, Q., Xie, D., Feng, S., and Stiller, J. (2020). Progressive Cactus is a multiple-genome aligner for the thousand-genome era. Nature 587, 246–251.

93. Garriga, E., Di Tommaso, P., Magis, C., Erb, I., Mansouri, L., Baltzis, A., Laayouni, H., Kondrashov, F., Floden, E., and Notredame, C. (2019). Large multiple sequence alignments with a root-to-leaf regressive method. Nature biotechnology 37, 1466–1470.

94. Szalkowski, A.M. (2012). Fast and robust multiple sequence alignment with phylogeny-aware gap placement. BMC bioinformatics 13, 129.

95. Loytynoja, A., and Goldman, N. (2008). Phylogeny-aware gap placement prevents errors in sequence alignment and evolutionary analysis. science 320, 1632–1635.

96. Steenwyk, J.L., Buida III, T.J., Li, Y., Shen, X.-X., and Rokas, A. (2020). ClipKIT: A multiple sequence alignment trimming software for accurate phylogenomic inference. PLoS biology 18, e3001007.

97. Price, M.N., Dehal, P.S., and Arkin, A.P. (2010). FastTree 2–approximately maximum-likelihood trees for large alignments. PloS one 5, e9490.

98. Risso, D., Ngai, J., Speed, T.P., and Dudoit, S. (2014). Normalization of RNA-seq data using factor analysis of control genes or samples. Nature biotechnology 32, 896–902.

99. Robinson, M.D., McCarthy, D.J., and Smyth, G.K. (2010). edgeR: a Bioconductor package for differential expression analysis of digital gene expression data. bioinformatics 26, 139–140.

100. Tscherner, A.K., McClatchie, T., Macaulay, A.D., and Baltz, J.M. (2023). Relationship of quantitative reverse transcription polymerase chain reaction (RT-PCR) to RNA sequencing (RNAseq) transcriptome identifies mouse preimplantation embryo reference genes. Biology of Reproduction 109, 601–617.

